# SatSeq for context-dependent genotype-to-phenotype mapping

**DOI:** 10.64898/2026.12.09.772749

**Authors:** Matthew Deyell, Amelia Ohnstad, Amitava Banerjee, Melissa Hubisz, Austin A. Varela, Alison Ambach, Eric Gardner, Mercedes A. Duran, Jenny Zhang, Rebecca Su, Emmanuel Spanos, Seung Mi Kim, Karolina Budre, Alban Ordureau, Jun Li, Samuel F. Bakhoum, Ashley M. Laughney

## Abstract

How protein sequence encodes function remains a central challenge in biology. This is especially true for pleiotropic regulators whose outputs depend on cellular and tissue contexts. Here we introduce SatSeq, which combines deep saturation mutagenesis and error-corrected DNA barcoding with single-cell transcriptomics and in vivo selection. We applied SatSeq to a library encompassing all 7,182 single-amino-acid substitutions in mouse STING, an innate immune adaptor that can both restrict or promote cancer progression. In syngeneic triple-negative breast cancer models, SatSeq linked individual substitutions to protein abundance, ligand-induced transcriptional responses, and fitness during primary tumor growth and metastasis. Metastasis-selected substitutions conferred no growth advantage in primary tumors and exposed regulatory effects poorly predicted by protein abundance or loss-of-function maps. Instead, mechanistic analyses linked this shared phenotype to distinct changes in signaling-complex competence and response duration. An assembly-rewired state, revealed by substitutions at P13, implicated reduced engagement of binding partner ATP2A2 in uncoupling higher-order STING assembly from productive IRF3 signaling. Another pro-metastatic state, probed by K337R, exhibited elevated basal and sustained ligand-induced signaling associated with altered post-translational regulation. SatSeq thus uses sequence variation to uncover adaptive protein states selected *in vivo*, providing a general framework for context-dependent genotype-to-phenotype mapping across biological systems.

## INTRODUCTION

Mapping how protein sequence encodes function is a central problem in biology. Single amino acid substitutions can alter protein abundance and localization^1–3^, molecular interactions^4^, or signaling behavior^5,6^, with consequences for cellular fitness^7^. However, function is a property of biological context as well as sequence. Functional outputs depend on dynamic protein states shaped by conformation, assembly, and partner engagement. As such, even the same amino acid substitutions can appear activating, inhibitory or neutral depending on the biological context and output measured^4,5,8,9^. Multiplexed assays of variant effects (MAVEs) systematically measure the consequences of sequence variation but often use low-dimensional readouts such as protein abundance, growth or reporter activity *in vitro*^4,5,10–14^. Each map is limited to the measured function, and an apparently neutral variant may have consequential effects under untested conditions. High-dimensional perturbation assays can resolve transcriptional and cellular states but are usually limited to whole-gene-level (i.e. all-or-nothing) perturbations or a small number of protein variants^5,15^. As variant libraries become increasingly comprehensive, the central challenge shifts from generating individual variants to measuring how their effects might change across disease-relevant cellular and *in vivo* contexts.

Stimulator of Interferon Genes (STING) provides an ideal test case for context-dependent sequence-to-function mapping. This endoplasmic reticulum (ER)-resident, innate immune adaptor couples cytosolic DNA sensing to multiple signaling pathways including type I interferon, NF-κB and stress-linked programs as well as autophagy/lysosomal degradation^16–21^. Cytosolic double-stranded DNA (dsDNA) is sensed by cGAS, which synthesizes the cyclic dinucleotide, 2’3’-cGAMP, a high-affinity ligand of STING. cGAMP binding promotes STING oligomerization and trafficking to the ER-Golgi intermediate, followed by lysosomal degradation that limits signaling, representing a negative feedback loop. The consequence of STING activation in cancer cells and the tumor microenvironment (TME) depends on signal intensity and duration, pathway activation history, post-translational regulation and binding partners^22–25^. These in turn dictate which functional outputs are engaged and the dynamic of such engagement. Outputs also have different sequence requirements; for example, interferon induction depends on STING’s C-terminal tail (CTT)^26^.

In cancer, STING activation can trigger type I interferon-dependent immune responses or promote disease progression. The latter is associated with chronic activation in the context of chromosomal instability (CIN)^27^, a hallmark of aggressive tumors. Ongoing chromosome missegregation generates rupture-prone micronuclei and chromatin bridges that persistently expose genomic dsDNA to the cytosol. In this setting, cancer cells attenuate interferon signaling downstream of STING while preserving other inflammatory and stress-linked programs that promote metastasis^16–18,25^. How STING’s sequence and regulation shape the balance and duration of these outputs during the various stages of cancer progression remain poorly understood.

We developed SatSeq to map context-dependent variant effects at scale, using STING as a case study. We coupled deep saturation mutagenesis and error-corrected DNA barcoding with single-cell transcriptomics and *in vivo* selection. Each engineered amino acid substitution served as a heritable probe of protein regulation, linking functional states to cellular phenotypes and fitness during cancer progression. We applied SatSeq to a library encompassing all 7,182 possible single-amino-acid substitutions in mouse STING across syngeneic triple-negative breast cancer models, measuring protein abundance, ligand-induced transcriptional responses, and fitness during primary tumor growth and spontaneous metastasis. Metastasis-selected substitutions conferred no overall primary tumor fitness advantage and revealed regulatory effects poorly predicted by loss-of-function (LOF) mutations. Instead, they preserved STING functions, while altering the balance and duration of downstream signaling. Mechanistic analyses implicated partner engagement in coupling higher-order STING assembly to productive IRF3 signaling and identified a tonic signaling state linked to altered post-translational regulation. SatSeq thus connects protein structure to adaptive protein states and context-dependent fitness *in vivo*.

## RESULTS

### SatSeq maps sequence to function *in vivo*

To map protein sequence to molecular, cellular and *in vivo* phenotypes, we generated a barcoded site-saturation library of mouse STING. We selected mouse STING to enable functional mapping in syngeneic, immunocompetent 4T1 and EO771.lmb models of triple-negative breast cancer, in which CIN-driven, tumor-intrinsic cGAS-STING signaling promotes metastasis and shapes the TME^18,25^. The core library comprised all 7,182 possible single-amino-acid substitutions across the 378-residue protein; 7,174 were synthesized directly and the remaining eight were generated by site-directed mutagenesis (**Fig. 1a**). We included a wild-type reference allele (REF), a null allele carrying two early stop codons (STOP), and 12 literature-annotated control alleles spanning constitutively active alleles (SAVI), as well as alleles with altered 2’3’-cGAMP binding and regulatory partner interactions (**Extended Data Table 1**).

**Fig. 1.**
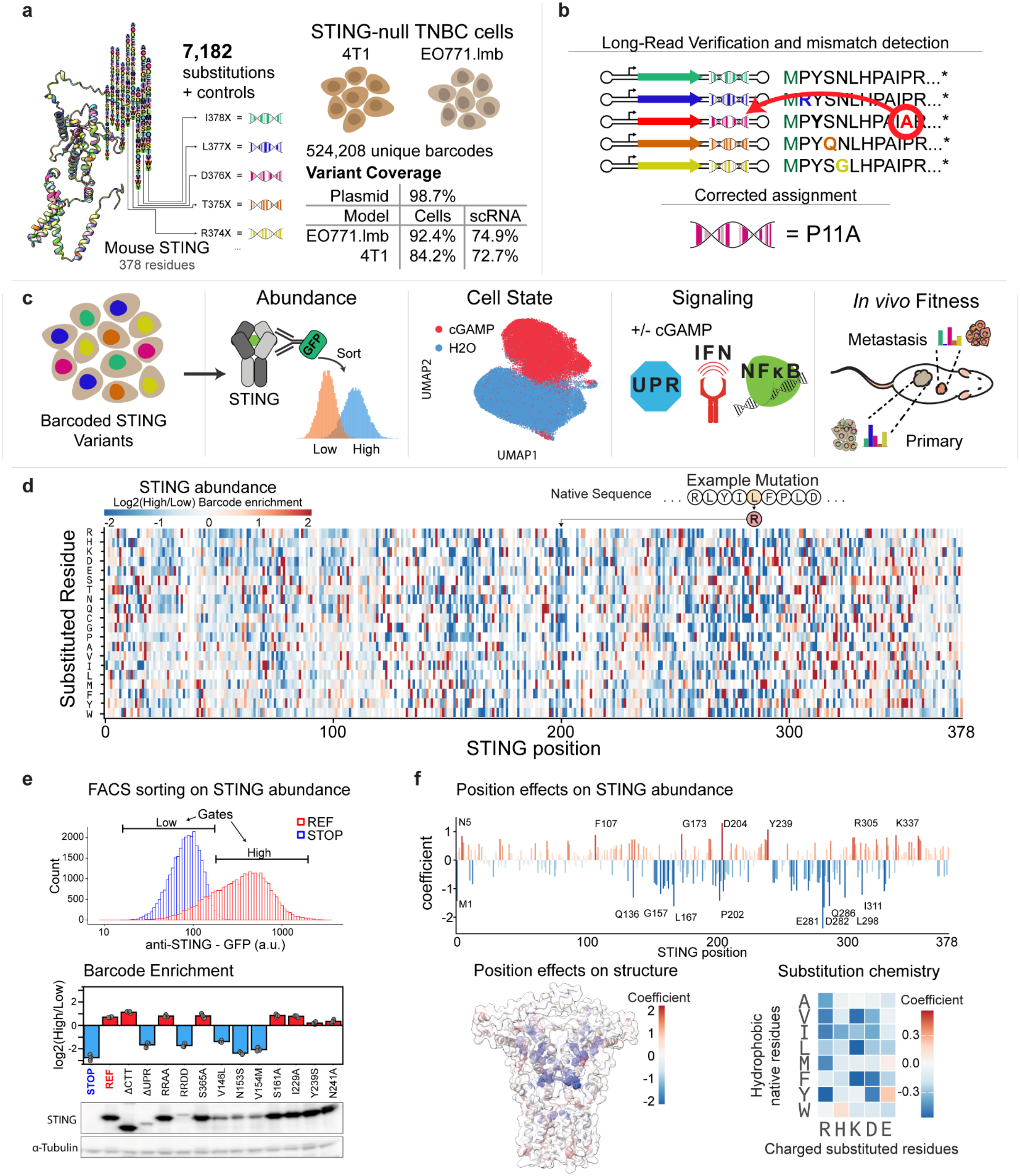
SatSeq couples deep saturation mutagenesis to molecular, single-cell and *in vivo* phenotypes. **a,** Design of the mouse STING SatSeq library. The core saturation library contains all 7,182 possible single amino acid substitutions across mouse STING, together with a wild-type reference allele, REF, and an early stop control, STOP, shown as N = 7,184 in the schematic. Twelve additional literature-annotated STING controls were included separately and are listed in Extended Data Table 1. **b,** PacBio HiFi long-read sequencing was used to link each coding substitution to its barcode pair and to construct an error-corrected barcode-to-variant dictionary. **c,** Overview of SatSeq phenotyping. Barcoded cells were stimulated with 2′3′-cGAMP or vehicle, profiled by FACS for protein abundance and signaling phenotypes, or scRNA-seq to cluster variants into pathway-specific effects. Barcoded cells were also injected into mice for *in vivo* fitness effects in the primary and metastatic tumors, along with corresponding *in vivo* scRNAseq. **d,** Heatmap of STING abundance effects for single amino acid substitutions. **e, Top:** Representative fluorescence-activated cell sorting gates used to measure STING abundance. Cells were immunostained with anti-STING antibody and sorted into STING-high and STING-low fractions using REF and STOP controls to define gates. **Bottom:** Barcode enrichment in STING-high relative to STING-low fractions compared with immunoblot analysis of STING abundance across control alleles. Bars show log2-transformed barcode enrichment, log(RPM high/RPM low), and immunoblots show STING protein relative to alpha-tubulin loading control. **f,** Bayesian mixed effects decomposition of the FACS enrichment data into additive positional effects and amino acid substitution effects. See Extended Data Fig.2 for details.

Each coding sequence was linked in the 3’ UTR to programmed positional and degenerate clonal barcodes, together with a 10X capture sequence, enabling each substitution to be tracked across protein-based flow sorting, single-cell RNA sequencing, and *in vivo* fitness selection assays (**Fig. 1a-c**; see methods). The library was stably expressed by lentiviral complementation in STING-deficient 4T1 and EO771.lmb triple negative breast cancer cells under the EF-1α promoter because much of STING regulation occurs post-translationally^28,29^. In this way, coding-sequence effects were separated from endogenous transcriptional regulation and mixed wild type-mutant STING complexes were avoided.

After assessing library coverage and correcting for any errors related to barcode-to-substitution matching arising from PCR artifacts, cloning errors, or lentiviral recombination (**Fig. 1b** and **Methods**), we identified 524,208 unique DNA barcodes and recovered 7,092 of 7,182 possible single-amino-acid substitutions in plasmid DNA (98.7% coverage) (**Extended Data Fig.1a-b**). After stable integration, we recovered 6,638 substitutions in EO771.lmb cells (92.4%) and 6,045 in 4T1 cells (84.2%). Furthermore, single-cell feature-barcode sequencing recovered 5,382 and 5,223 substitutions in EO771.lmb and 4T1 cells, respectively (74.9% and 72.7% coverage, respectively; **Extended Data Fig.1a**), enabling whole-transcriptome profiling of thousands of STING substitutions. Abundance and fitness were analyzed at both the substitution and position levels, whereas single-cell transcriptional effects were summarized across substitutions at each position.

### STING abundance depends on discrete sequence features

Prior to inferring functional consequences of individual amino acid substitutions, we sought to first quantify STING protein abundance across the SatSeq library. Differences in abundance have been linked to metastatic potential^25^ and could confound interpretation of downstream signaling^30^ (**Fig. 1d**). 4T1 cells expressing the STING variant library were stained with a fluorescent anti-STING antibody and sorted into STING-high and STING-low fractions using FACS, with REF and STOP controls defining the gates (**Fig. 1e**). Log-transformed barcode enrichment in the STING-high relative to the STING-low fraction yielded substitution-level abundance scores, validated by immunoblotting 14 individually subcloned alleles (**Fig. 1e; Extended Data Table 1**). We used a Bayesian mixed-effects model to separate effects of residue position, amino acid exchange and their interaction (**Fig. 1f; Extended Data Fig. 2a-d; see Methods**). The resulting landscape identified previously unannotated STING abundance-sensitive positions, including F107, Q136, G157, L167, P202, D204, Y239, E281, D282, R305, I311 and K337 (**Extended Data Fig. 2c**). Hydrophobic-to-charged substitutions generally reduced protein abundance, consistent with disruption of core packing and protein folding (**Fig. 1f)**^31^. Substitutions in the ligand-binding domain’s α3 helix (E281-L298) also altered STING abundance (**Extended Data Fig. 2d**). These effects may reflect activation-dependent turnover, a mechanism implicated in the reduced abundance of constitutively active SAVI variants^32^. Yet measured abundance does not by itself distinguish altered folding, synthesis or turnover.

To compare the experimentally derived substitution-abundance relationship with *in silico* predictions of folding stability, we ran three models: ThermoMPNN^33^, ProteinMPNN^34^, and DeepDDG^35^. Structure-based predictions captured broad regions of STING stability, but predicted widespread destabilization where cellular abundance was often preserved experimentally (**Extended Data Fig.3A-D**). Importantly, at the substitution level, predicted stability correlated weakly with measured abundance (ThermoMPNN^33^, R = 0.17, ProteinMPNN-ddG^34^, R = 0.14, DeepDDG^35^, R = 0.18; all P < 0.001; Pearson correlations, two-sided tests; **Extended Data Fig. 3e-j**). Predicted folding stability and cellular abundance are distinct properties. Their weak correlation underscores the need for an experimental abundance baseline. This is critical to distinguish subsequent signaling, assembly and partner-engagement phenotypes from simple protein loss.

**Fig. 2.**
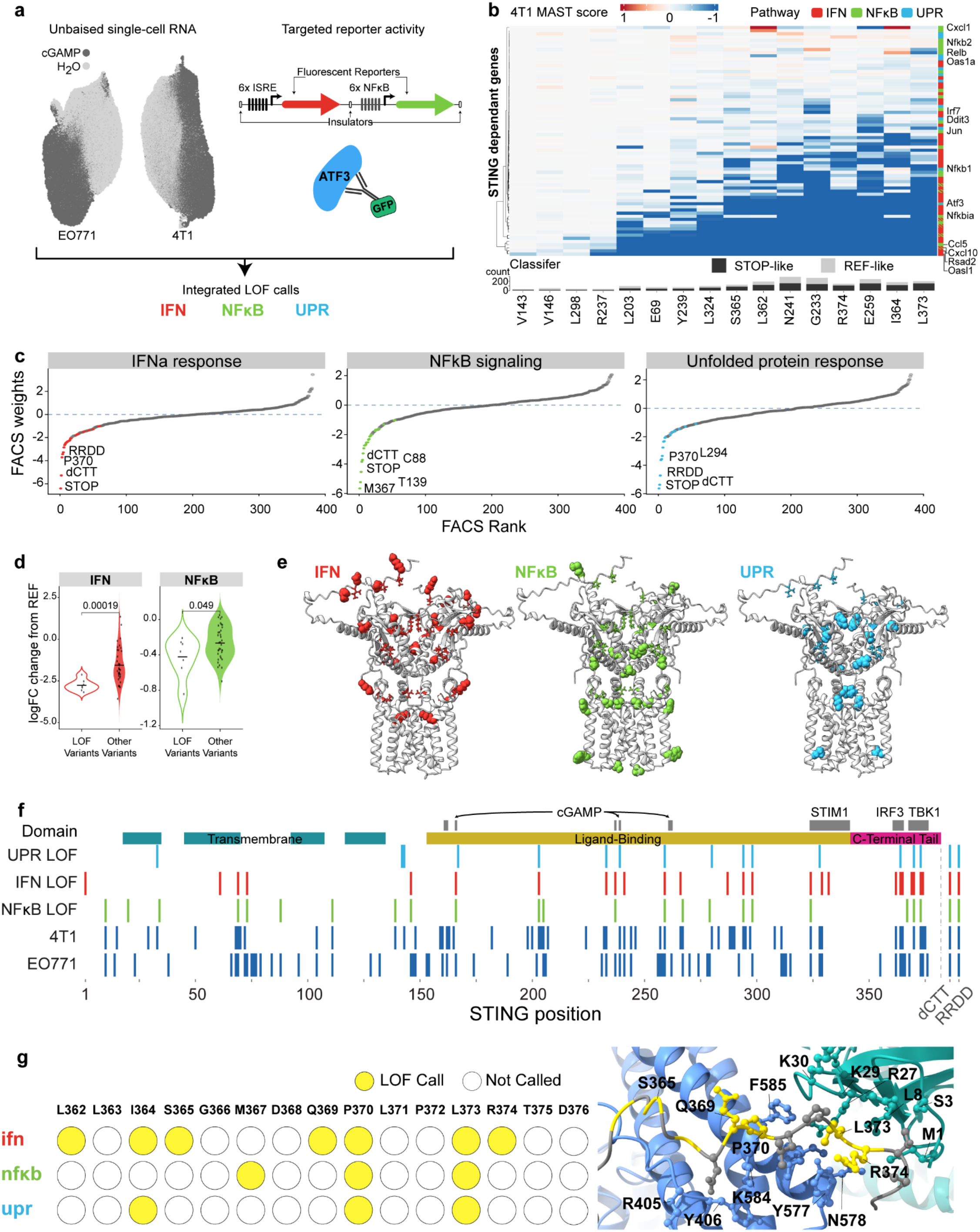
STING outputs share structural regions but diverge at individual residues. **a**, Left: Joint UMAP embedding of 4T1 and EO771.lmb STING variant libraries after stimulation with 2′3′-cGAMP or vehicle. Each point represents a single cell assigned to a STING barcode. **Right:** Orthogonal reporter strategy for pathway-specific validation. The dual reporter contains six interferon-stimulated response elements and six NF-κB response elements driving fluorescent reporters. ATF3 was immunostained to quantify relative protein levels for each variant. Fluorescent reporters and immunostained cells were sorted by FACS as described in Fig. 1. The results of both scRNAseq and targeted reporters was integrated to call loss-of-function (LOF) variants for IFN, NF-κB and UPR functions. **b, Top**: Heatmap of STING-dependent differential gene expression across positional variants after cGAMP stimulation. Genes were restricted to STING-dependent genes whose cGAMP response differed between REF and STOP cells. Top tracks show pathway scores for STING abundance, ATF3, interferon and NF-κB. Bottom tracks indicate positions called as unfolded protein response, interferon or NF-κB loss of function. MAST scores are shown relative to REF. **Bottom:** A supervised classifier was used to predict if cells were STOP-like or REF-like based on their single-cell transcriptome. **c,** Ranked FACS enrichment scores for cGAMP-induced interferon, NF-κB and ATF3 or unfolded protein response readouts. Colored points indicate positions called LOF for each pathway. **d,** Cells carrying selected LOF positions were compared with other variants after cGAMP stimulation using flow cytometry. P = 0.00019 for interferon LOF variants and P = 0.049 for NF-κB LOF variants versus other variants. Statistical test: Wilcoxon two-sided. **e,** AlphaFold model of mouse STING with LOF positions separately mapped for three functional outputs: interferon (Red), NF-κB (Green) and unfolded protein response (Cyan). In total, SatSeq identified 25 interferon, 22 NF-κB and 15 unfolded protein response LOF positions. **f,** Linear schematic of LOF calls for each pathway, or as called by scRNAseq classifier (dark blue) in either 4T1 or EO771.lmb cell lines. Top track shows STING domain structure and known protein binding sites. **g,** Residues known to bind to the TBK1 active site are enriched for LOF (highlighted in yellow).

**Fig. 3.**
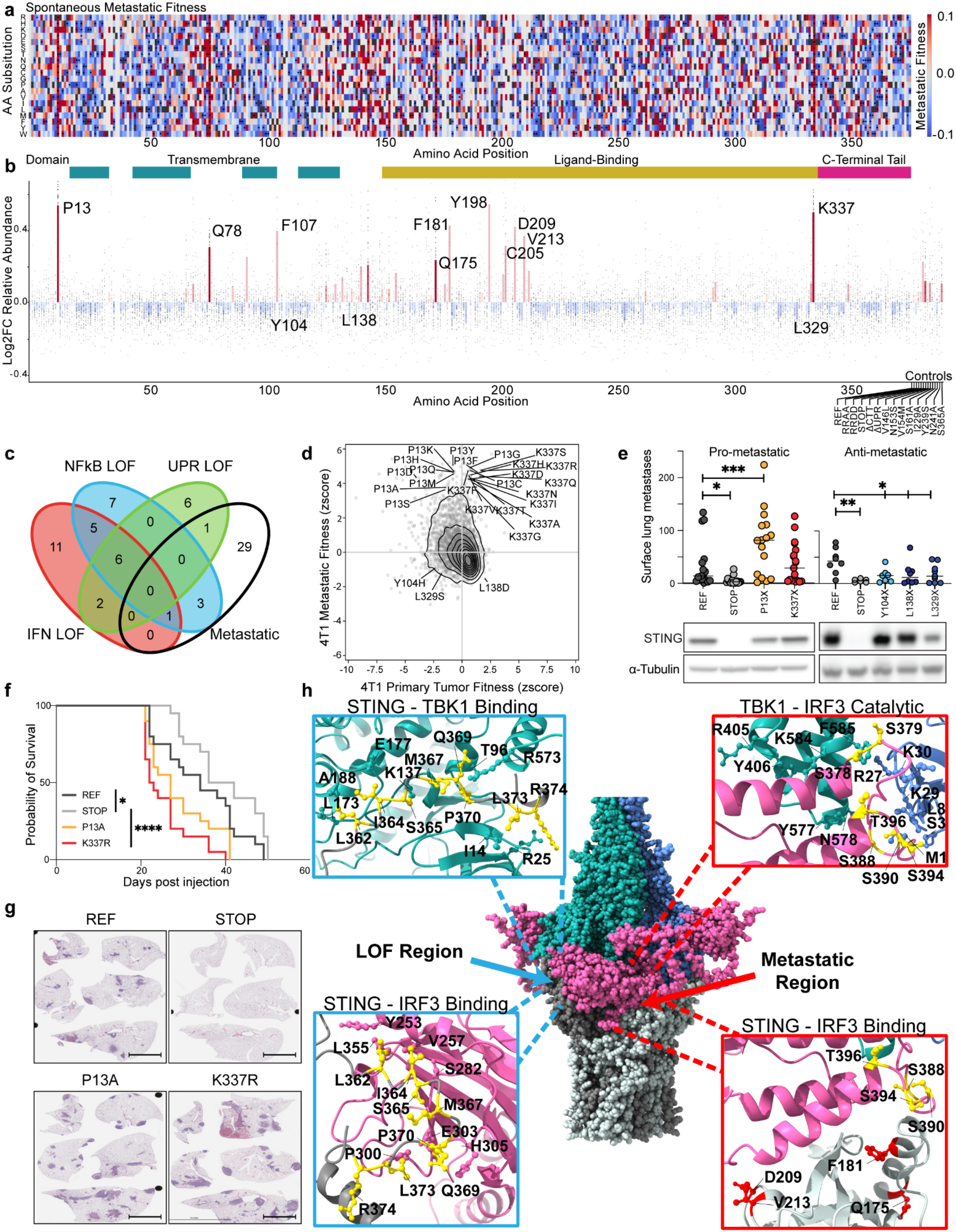
Metastasis selects STING signaling states beyond loss-of-function. **a,** Heatmap of 4T1 lung-metastatic fitness across STING single amino acid substitutions. Fitness is the REF-normalized log2 change in barcode relative abundance between primary tumor and lung metastasis after *in vivo* selection. Red indicates increased metastatic fitness, and blue indicates depletion (n = 30 mice). Below: Domain annotations of STING protein. **b,** Median position-level metastatic fitness across STING variants calculated from data in panel A. Grey points represent individual substitutions and bars show residue position-level enrichment or depletion. Specific pro- and anti-metastatic variants are highlighted. **c,** Overlap between positions called as Loss-of-function (LOF) or Metastatic (fitness is >1 standard deviation above REF). **d,** Comparison of 4T1 primary tumor fitness and 4T1 spontaneous metastatic fitness (n = 30 mice). Labeled positions indicate strongly enriched or depleted metastatic variants. **e,** Quantification of surface lung metastases after tail-vein injection of reconstructed STING variants. X denotes all possible missense mutations at a given position. P13X increased surface lung metastases relative to REF, P = 0.028, whereas K337X showed a directionally consistent but non-significant increase, P = 0.353. Y104X, L138X and L329X reduced surface lung metastases relative to REF, P = 0.019, P = 0.028 and P = 0.036, respectively. Immunoblots below show STING expression for each reconstructed variant, with alpha-tubulin as loading control. Statistical test: Mann-Whitney one and two tailed for pro and anti-metastatic respectively. **f,** Kaplan-Meier survival analysis after tail-vein injection of cells expressing REF, STOP, P13A or K337R. P13A and K337R shortened survival relative to controls. * P=0.0289, **** P<0.0001 Mantel-Cox test. (n = 20 mice at risk per condition) **g,** Representative H&E-stained lung sections from mice injected by tail-vein with 4T1 Sting knockout cells expressing REF, STOP, P13A or K337R STING. Lungs were collected 14 days after injection. Scale bar: 5mm.**h,** Structural mapping of position-level metastatic fitness onto AlphaFold3-predicted mouse STING/TBK1/IRF3 complex. Insets: Lower Left) IRF3/STING binding groove. STING LOF positions are highlighted in yellow. Upper Left) TBK1/STING binding groove. STING LOF positions highlighted in yellow. Upper Right) TBK1 catalytic site with IRF3 (pink) phosphorylated residues highlighted in orange. Lower Right) IRF3 CTT and STING binding site. Metastatic Residues in STING highlighted in red.

### Shared structural regions support distinct STING signaling outputs

With this abundance baseline, we next asked which residues of STING support its different signaling outputs. These include TBK1-IRF3-dependent interferon induction^19,36^ and NF-κB and stress programs implicated in metastasis^25^. We stimulated 4T1 and EO771.lmb triple negative breast cancer cells expressing the STING variant libraries with 2′3′-cGAMP. Single-cell RNA sequencing linked substitutions across STING to genome-wide transcriptional responses (**Fig. 2a**). Comparing REF and STOP controls identified 772 genes that exhibited STING-dependent responses to 2’3’-cGAMP stimulation. We intersected these genes with IFNα, NF-κB and unfolded protein response (UPR) pathways to identify positions with impaired signaling in one or more outputs (**Fig. 2b**). This could include total LOF where all signaling output is lost or selective LOF whereby individual signaling outputs are impaired or exhibit altered dynamics.

To improve coverage of sparsely sampled positions, we integrated single-cell transcriptional profiles with pooled FACS measurements of interferon and NF-κB reporter activity and ATF3 immunofluorescence as a readout of proteotoxic stress (**Fig. 2c; Extended Data Fig. 4a-i**; see Methods). Position-level single-cell pathway scores correlated with corresponding FACS measurements (R = 0.402, 0.260 and 0.318, for interferon, NF-κB and UPR, respectively; **Extended Data Fig. 5a;** see Methods) and were concordant across 4T1 and EO771.lmb models (R = 0.922, 0.901 and 0.506, respectively; **Extended Data Fig. 5b**). A supervised classifier was used to assign transcriptional responses as more REF-like or STOP-like, and further supported integrated LOF calls (**Extended Data Fig. 5c,d**; see Methods).

Positions classified as LOF in at least one pathway (interferon, NF-κB or UPR) were more evolutionarily conserved than other positions (P = 8.6 × 10−5; **Extended Data Fig. 5e**). Most substitutions at these positions retained protein abundance within one standard deviation of the library mean, indicating that signaling defects generally occurred without substantial protein loss. We validated SatSeq predictions using targeted qRT-PCR and dual interferon/NF-κB reporter assays of individually subcloned variants and control alleles (**Fig. 2d; Extended Data Fig. 5f**).

The integrated map identified 25 interferon, 22 NF-κB and 15 UPR LOF positions (**Fig. 2e,f**). Six positions were impaired in all three measured outputs. Structural mapping of LOF positions recovered established signaling determinants within the cGAMP-binding core of the ligand-binding domain, regulatory region (residues 325-336) associated with binding partner STIM1^37^, and the C-terminal IRF3- and TBK1-recruitment region (approximately residues 360-375)^36^ (**Fig. 2f,g**). SatSeq also revealed a previously unassigned signaling-sensitive cluster at the transmembrane-cytosolic interface (I10, Y20, K61, E69, V73, C88, T139, E142, V143 and V146), suggesting functional coupling between the membrane-embedded region of the protein and its cytosolic ligand-binding domain (**Fig. 2e**). Although interferon, NF-kB and UPR signaling generally depend on overlapping structural regions, individual residues within them showed output-selective biases (**Fig. 2f,g**). For example, 8 out of 15 residues in the IRF3/TBK1 binding domain (L362-D376) residues were called LOF for at least one function, but only two (P370, L373) exhibited total loss of all three outputs. Thus, SatSeq resolved both shared requirements for ligand-induced signaling and residue-specific determinants of pathway selectivity.

### Disease stage-specific functions of STING in cancer progression

We next asked whether the sequence requirements for ligand-induced STING signaling in culture predicted selection during metastasis *in vivo*. Prior work established that tumor-intrinsic STING promotes metastasis through non-cell-autonomous mechanisms^16,18^. We therefore performed competitive fitness assays in immunocompetent, syngeneic models of triple-negative breast cancer (4T1 and EO771.lmb). We asked whether loss or altered dynamics of one or more signaling outputs predicted metastatic selection, or whether selection exposed additional modes of STING regulation. Following orthotopic implantation, barcode abundance was measured in matched injected cell populations, primary tumors as well as spontaneous lung metastases (observed in the 4T1 model). In parallel, tail-vein assays in 4T1 and EO771.lmb models assessed experimental lung colonization. Multiple clonal barcodes per substitution provided internal replicates, and substitution-level fitness was quantified relative to the pro-metastatic REF control (**Fig. 3a; Extended Data Fig. 6a,d,g,j**). We summarized position-level fitness using substitution averages (**Fig. 3b, Methods**) and a Bayesian mixed-effects model (**Extended Data Fig. 6b,e,h,k, Methods**).

Most substitutions were neutral or depleted relative to REF, consistent with fitness costs reported in large-scale mutational selection experiments^38,39^. Fitness effects were highly reproducible across mice at each stage of cancer progression (**Extended Data Fig. 7a**). Independent processing of genomic DNA from the same tumor yielded concordant barcode estimates (ρ = 0.87-0.91, P < 0.001) (**Extended Data Fig. 7b**), while barcode distributions argued against PCR amplification or founder bottlenecks as primary drivers of recurrent selection (**Extended Data Fig. 7c**). Fitness during experimental lung colonization correlated with spontaneous 4T1 metastatic fitness (R = 0.75, P < 0.001; **Extended Data Fig. 7d**). Ten positions, P13, Q78, F107, Q175, F181, Y198, C205, D209, V213 and K337, were enriched in both spontaneous metastasis and lung colonization assays (**Fig. 3b and Extended Data Fig. 7d**), supporting reproducible selection of specific STING states across experimental settings.

Interferon suppression and elevated NF-κB and stress signaling have been implicated in STING-dependent metastasis^25^, and this was mostly consistent with our controls. Our interferon LOF controls^26^, ΔCTT and S365A, did show a modest metastatic advantage (Fig. 3b). Likewise, the stress-response-defective RRDD^21^ allele was not enriched during metastasis, as expected (**Fig. 3b**). However, the outright loss of these individual signaling outputs, measured after 2’3’-cGAMP stimulation in culture, did not reliably predict metastatic fitness (**Fig. 3c**). Of the 34 positions with a metastatic fitness >1 SD above the REF control, only 5 were called as LOF for at least one signaling output and none showed IFN-specific LOF as might be expected.

Interestingly, there was no correlation between variants selected during metastasis and those enriched in primary tumors. Primary tumor fitness was reproducible across 4T1 and EO771.lmb models (R = 0.63, P < 0.001; **Extended Data Fig. 7e**) but did not predict metastatic enrichment (**Fig. 3d**). Thus, STING substitutions with little effect on primary tumor growth could enhance metastatic fitness. These stage-dependent consequences highlight the importance of studying protein variants in disease-relevant biological contexts. In addition, neither sequence conservation nor protein abundance explained metastatic fitness (**Extended Data Fig. 7f,g**). We also asked whether metastasis-selected variants simply reflected lack of antigenicity of the mutant protein. To address this, we predicted changes in MHC-I peptide binding for each variant and found little association with metastatic fitness (R = −0.04, P = 0.006; **Extended Data Fig. 6m-o**; see Methods).

To experimentally validate the metastasis screen, we independently reconstructed pools of substitutions at two metastasis-enriched positions, P13 and K337, and three metastasis-depleted positions, Y104, L138 and L329. P13X significantly increased surface lung metastases relative to REF, whereas K337X showed a similar trend without reaching statistical significance. Individual P13A and K337R substitutions each led to reduced animal survival after tail-vein injection (**Fig. 3f**), and representative histology confirmed more extensive lung lesions with P13A and K337R than with REF or STOP (**Fig. 3g**). On the other hand, Y104X, L138X and L329X each significantly reduced metastatic burden (**Fig. 3e**). None of the tested variants abolished STING protein expression (**Fig. 3e**).

We next mapped signaling LOF residues and the ten recurrently metastasis-enriched positions onto an AlphaFold3-predicted mouse STING-TBK1-IRF3 complex to identify candidate regulatory surfaces (**Fig. 3H**). As expected, signaling LOF residues clustered on the STING C-terminal tail (CTT) involved in recruitment and phosphorylation of TBK1 and IRF3 for interferon induction^36^. These included L362, I364, S365, M367, Q369, P370, L373 and R374. In contrast, several metastasis-enriched positions localized near a distinct predicted interface between STING and the IRF3 C-terminal region. Six positions, Q175, F181, Y198, C205, D209 and V213, clustered near the modeled IRF3 C-terminal autoinhibitory region^40^ in the predicted complex (**Fig. 3H**), with D209 and V213 positioned closest to IRF3. This candidate interface was spatially distinct from the C-terminal recruitment region enriched for signaling LOF residues, suggesting a candidate interface that could alter STING-IRF3 coupling. The model does not establish a direct interaction or its functional consequences.

Together, these findings reveal disease stage-specific effects of STING sequence variation and show that signaling loss-of-function poorly predicts metastatic fitness. Positions P13 and K337 were recurrently selected across metastasis assays and independently validated in vivo. These positions lie outside the modeled TBK1 and IRF3 interfaces, offering an exciting opportunity to study how features in other regions of STING may coordinate the degree and balance of pathway activity. We next examined the transcriptional programs associated with metastatic selection and used P13A and K337R to investigate their underlying regulatory mechanisms.

### SatSeq reveals two distinct paths for STING-driven metastasis

We next asked whether transcriptional features associated with metastasis were already detectable in primary tumors. We profiled tumor cells from 4T1 primary tumors containing the SatSeq library by single-cell RNA sequencing (**Fig. 4a**). Hotspot gene co-expression analysis^41^ identified three major modules enriched for proliferation, interferon signaling, and NF-κB/stress programs (**Fig. 4a,b; Extended Data Fig. 8**; see Methods). Cells carrying substitutions at metastasis-enriched positions had higher proliferation and lower interferon module scores than cells carrying substitutions at other positions (**Fig. 4c**). These transcriptional differences were present despite the absence of a general primary tumor fitness advantage (**Fig. 3d**).

**Fig. 4.**
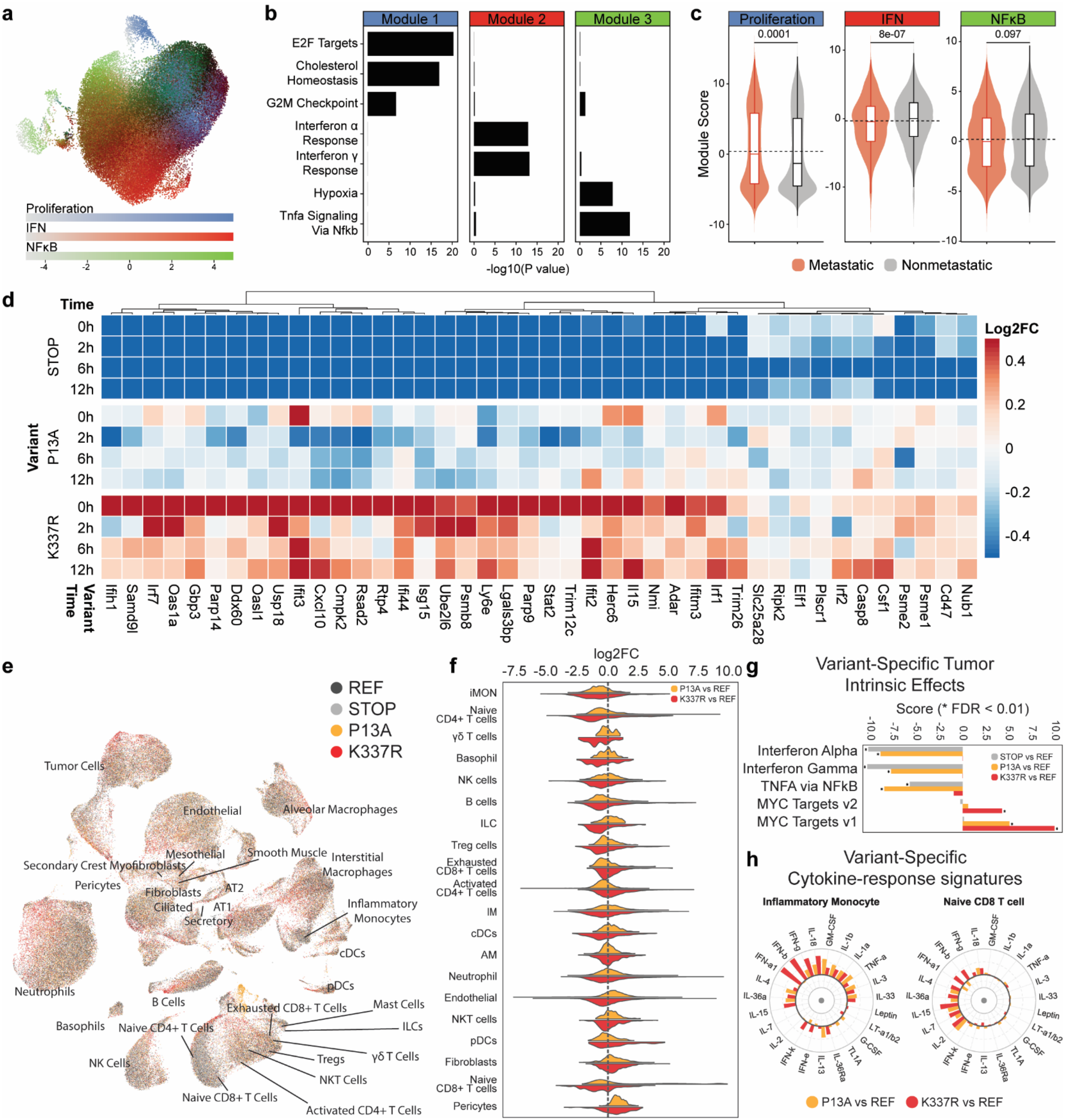
Metastasis-selected STING states are associated with distinct tumor cell programs and microenvironments. **a,** UMAP embedding of scRNA-seq data from tumor cells recovered from primary tumors, colored by Hotspot module scores. Modules correspond to proliferation, interferon and NF-κB or stress-associated programs. **b,** Hallmark gene set enrichment for Hotspot modules. **c,** Single-cell module scores comparing cells carrying metastatic and non-metastatic STING positions. Cells carrying metastatic positions showed higher proliferation module scores and lower interferon scores overall; NF-κB or stress-associated scores were heterogeneous. P values are indicated on the plot. Statistical test: Wilcoxon two-sided. For *in vivo* screens, n = 20 mice per cell line for orthotopic implantation unless otherwise indicated. **d,** Expression of STING-dependent interferon, NF-kB and stress/UPR gene sets shown for 4T1 cells expressing REF, STOP, P13A or K337R at the indicated times after cGAMP stimulation. Lines show mean +/- s.e.m. across 2 biological replicates. Extended gene level analysis is shown in **Extended Data** Fig. 9. **e,** scRNAseq UMAP projection of metastatic lung lesions from BALB/c mice injected with 4T1 cells expressing either REF, STOP, P13A, or K337R STING and labeled with CellAssign (n = 2 mice per condition). **f,** Neighborhood-level differential-abundance estimates in the metastatic tumor microenvironment from BALB/c mice, relative to REF STING. Cells are assigned to neighborhoods, and neighborhood abundance is quantified per biological sample. **g,** Transcriptional Hallmark analysis of Tumor cells in the metastatic tumor microenvironment from BALB/c mice, relative to REF STING. **h,** Immune Response Enrichment Analysis Iris plots for inflammatory macrophages and Naïve CD8 T cells. Linear radial scale is from −0.035 (innermost circle) to 0.07 (outermost circle), zero is the bold circle. Bar heights denote the IREA cytokine response score calculated from P13 vs REF and K337 vs REF MAST cell-type-specific differential gene expression.

We next examined how individual metastasis-promoting variants affect basal transcription and responses to stimulation. We used bulk RNA sequencing to profile P13A- and K337R-expressing cells before and at 2 h, 6 h, and 12 h after 2’3’-cGAMP stimulation. REF and STOP served as controls (**Fig. 4d**, **Extended Data Fig. 9**). P13A showed lower expression of many interferon-responsive genes than REF after stimulation. In contrast, K337R showed elevated basal expression of inflammatory genes, consistent with tonic activity. Many of these transcripts remained above REF at later time points. Thus, a shared metastatic phenotype was compatible with distinct basal and stimulated transcriptional states.

We then asked whether these variants also distinguished tumor and immune programs within the metastatic niche itself. Single-cell RNA sequencing of lung metastases derived from the same four 4T1 genotypes captured cells from both the tumor and its immune microenvironment (**Fig. 4e**). P13A- and K337R-derived metastases showed modest reductions in the relative abundance of monocyte and lymphoid subpopulations compared to REF (**Fig. 4f**). Within metastatic tumor cells, P13A exhibited reduced interferon and NF-κB pathway activity relative to REF. K337R-expressing cells did not show the same reduction in interferon-associated genes; but maintained low levels of interferon expression previously linked to immune suppression^42^. Both variants showed enrichment of MYC target genes, strongest in K337R (**Fig. 4g**).

Tumor-intrinsic STING states were also associated with distinct cytokine-response signatures in host immune cells^43^. Inflammatory monocytes from P13A metastasis showed more prominent GM-CSF, TNF, IL-4 and IL-13 response signatures than those from K337R metastases. K337R metastases showed stronger type I interferon-response signatures in both inflammatory monocytes and naïve CD8+ T cells. In naïve CD8+ T cells, IFN-α1 and IFN-β response scores were positive for K337R but negative for P13A relative to REF (**Fig. 4h**). Together, these findings link a shared metastatic phenotype to distinct tumor-cell response patterns – which intern, are associated with altered immune cytokine responses in the lung metastatic niche.

### STING complex regulation shapes output and persistence

The distinct transcriptional responses of P13A and K337R, despite their shared metastatic advantage, prompted us to investigate the specific aspects of STING regulation each substitution altered. Because STING activation depends on higher-order assembly^44^, we classified metastasis-selected positions by their intramolecular (self) or intermolecular (assembly) contacts in predicted structures across monomeric, dimeric and tetrameric STING models (**Fig. 5a**; see Methods). P13 occupied an N-terminal assembly-contact region, whereas K337 occupied a C-terminal self-contact region. We examined IFN signaling-complex competence, defined as the capacity to support productive IRF3 signaling, together with the duration of pathway activity. After 2′3′-cGAMP stimulation, P13A substitution reduced IRF3 phosphorylation despite robust TBK1 phosphorylation (P = 0.0253, Dunnett’s test; **Fig. 5b**). Consistent with this, P13X substitution pools preferentially reduced interferon relative to NF-κB reporter activity, which is dependent on TBK1 but not IRF3. In contrast, K337X pools largely preserved both IFN and NF-κB outputs (**Fig. 5c**). Reporter findings were validated using qRT-PCR, as evidenced by attenuation of ISG induction in P13A-expressing cells, but not in their K337R-expressing counterparts (**Fig. 5d**).

**Fig. 5.**
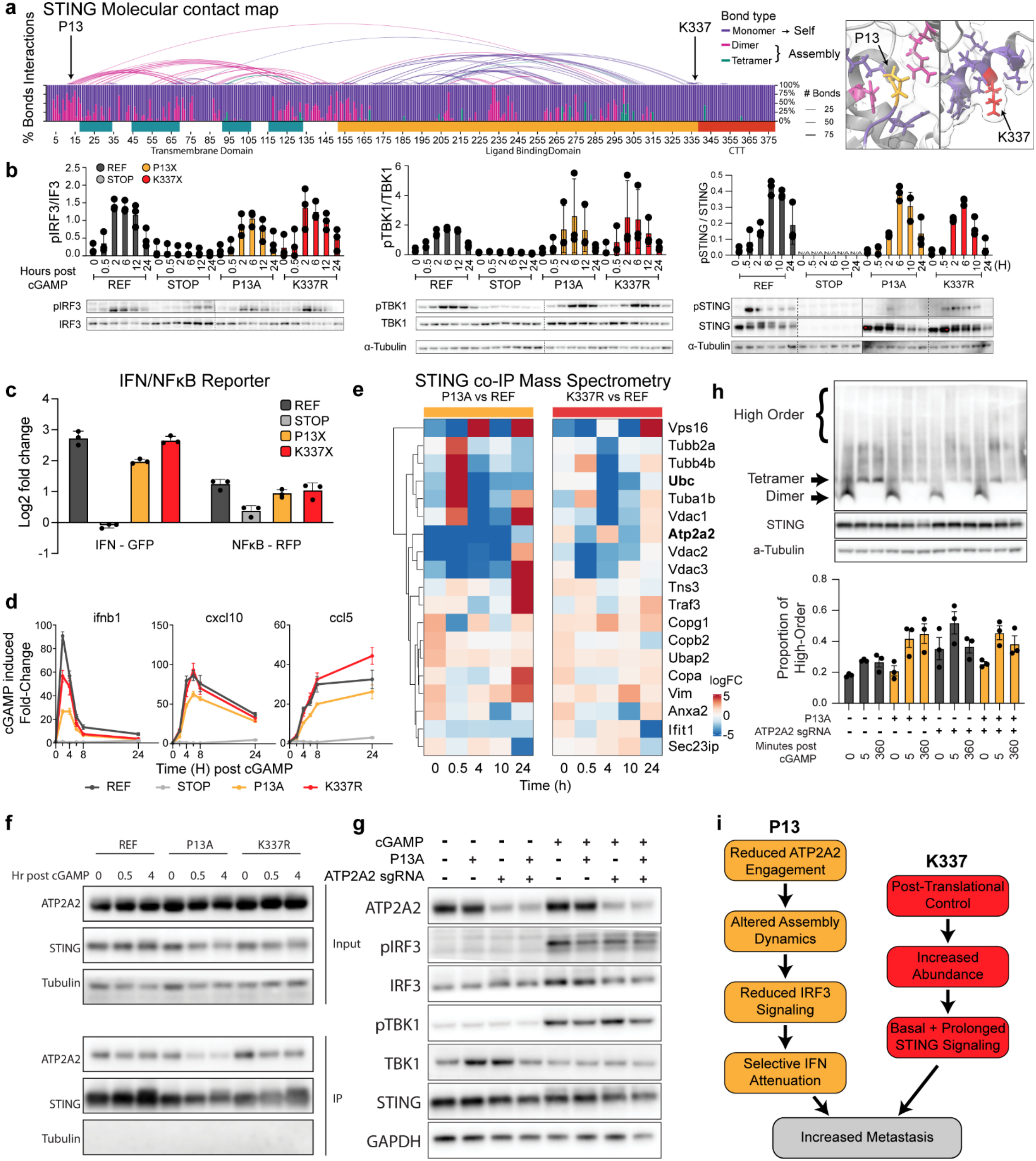
Metastasis-selected STING states reveal separable control of assembly competence and signal persistence. **a,** Contact map of STING residues in the monomer, dimer and tetramer structural models. Arcs indicate intramolecular or intermolecular contacts, and bar height denotes the fraction of bonds by contact class at each residue. Right: 3D structure of P13 and K337 with self-interacting residues highlighted in purple and assembly-interacting residues highlighted in fuchsia. **b,** Immunoblot time courses and quantification of phosphorylated IRF3, TBK1 and STING after cGAMP stimulation in cells expressing REF, STOP, P13A or K337R. Data show mean ± s.e.m. from 3 independent experiments. **c,** IFN-GFP and NF-κB-RFP reporter activation after cGAMP stimulation in cells expressing REF, STOP, P13X or K337X. P13X selectively reduced interferon reporter output while maintaining NF-κB reporter activity. **d,** qRT-PCR quantification of cGAMP-induced Ifnb1 Cxcl10, and Ccl5 expression in REF, STOP, P13A and K337R cells after acute cGAMP stimulation. **e,** Heatmaps show bait-normalized log2 changes in co-immunoprecipitated proteins for P13A or K337R relative to REF at matched times after cGAMP stimulation. Only proteins meeting predefined abundance and statistical criteria in at least one time point are shown. ATP2A2 and Ubc are highlighted as the leading interaction changes associated with P13A and K337R, respectively. The complete interactome is shown in **Extended Data** Fig. 10. **f,** Co-Immunoprecipitation of STING with ATP2A2. **g,** Immunoblot in REF and P13A in ATP2A2-targeted CRISPR deletion cell lines with and without 2 hours of cGAMP stimulation. **h,** Blue-native PAGE analysis of STING complexes after cGAMP stimulation in cells expressing REF or P13A. Quantification shows high order STING complexes relative to total STING. **i, Working model.** P13A reduces ATP2A2 engagement and generates higher-order STING assemblies that are comparatively inefficient at activating IRF3-dependent interferon. K337R is associated with prolonged STING availability and sustained signaling in culture, consistent with altered post-translational control that may facilitate chronic or tonic STING signaling *in vivo*. These states expose separable control of STING assembly competence and signal lifetime during metastatic selection.

Given the position of P13A in the 3D protein structure and its potential impact on intermolecular assembly, we profiled the STING interactome by co-immunoprecipitation followed by mass spectrometry in REF-, P13A-, and K337R-expressing tumor cells. Samples were collected before and at 30 min, 4 h, 10 h and 24 h after 2’3’-cGAMP stimulation (**Fig. 5e, Extended Data Fig. 10**). Most co-recovered proteins were shared between P13A and K337R. However, less ATP2A2/SERCA2 was recovered with P13A. This ER-associated calcium pump has been implicated in STING activation and higher-order oligomerization^45^. Targeted co-immunoprecipitation confirmed lower ATP2A2 association with P13A relative to REF and K337R after 2’3’-cGAMP stimulation (**Fig. 5F**).

To test ATP2A2’s role in STING signaling, we depleted ATP2A2 by CRISPR in REF- and P13A-expressing cells. In REF-expressing cells, depletion selectively reduced cGAMP-induced IRF3 phosphorylation without reducing TBK1 phosphorylation (**Fig. 5G**). This pattern resembled the signaling P13A phenotype, in which interferon signaling was selectively uncoupled from other STING outputs. Taken together, these findings support a role for ATP2A2 in IRF3 activation and implicate reduced ATP2A2 engagement in the P13A phenotype.

High-order STING assembly was shown to be required for trans-activation of TBK1 and downstream IRF3 signaling^45^. We therefore asked whether P13A or loss of ATP2A2 disrupted higher order STING oligomerization. Surprisingly, we observed increased STING oligomerization in P13A-expressing cells compared with their REF-expressing counterparts after cGAMP stimulation (p = 0.03 at 6 hours; **Fig. 5h**). Furthermore, increased STING assembly was also seen in REF-expressing cells upon ATP2A2 depletion (**Fig. 5h**), whereas ATP2A2 depletion in P13A-expressing cells had a minimal effect. The combined perturbation was smaller than the sum of individual effects on this fraction (antagonistic interaction, p = 0.00595, factorial ordinary least-squares model). Collectively, these unexpected findings reveal a novel mechanism mediated by ATP2A2 binding that uncouples higher-order complex formation from interferon – but not NF-kB – signaling downstream of STING.

Unlike P13A, K337R implicated a different aspect of STING complex regulation: tonic signaling. Ubiquitination and SUMOylation at K337 have been linked to STING activation and turnover ^6,46,47^, making altered post-translational control a candidate explanation for the pro-metastatic phenotype observed with substitutions at this site. Consistent with a change in ubiquitination, K337R showed reduced co-recovery of ubiquitin-C in the interaction proteomics (**Fig. 5e**) and prolonged signaling across phosphorylation and transcriptional readouts (**Fig. 5b**, **Fig. 4d**). Total STING protein levels also remained elevated for longer after ligand-induced activation (**Fig. 5b**). Together, these observations suggest lingering K337R mutant STING protein levels and identify a state with elevated basal and sustained ligand-induced signaling. Thus, delayed turnover leading to chronic downstream signaling in tumor cells is a likely explanation for the *in vivo* phenotype at the K337R substitution. Indeed, chronic cancer-derived interferon signaling was shown to promote resistance to immune checkpoint blockade^42^, illustrating how signaling duration can alter immune outcomes.

Together, these findings link metastatic fitness to distinct changes in STING signaling competence and duration (**Fig. 5i**). The ATP2A2 results implicate partner engagement in coupling high-order STING assembly to productive IRF3 signaling, whereas K337R reveals prolonged STING availability and sustained signaling consistent with altered post-translational control. SatSeq thus connects protein regulation to context-dependent selection *in vivo*, revealing functional states whose metastatic effects are poorly predicted by protein abundance or a single measure of pathway activity.

## Discussion

Sequence-to-function maps depend on the protein activity measured and its biological context. Recent maps of KRAS, LAT and STING have linked sequence variation to partner interactions, allosteric regulation and pathway outputs^4,5,8^. SatSeq extends these approaches by experimentally connecting molecular and cellular phenotypes to fitness selection in vivo. Error-corrected barcoding allows one to robustly connect variant effects across protein abundance, signaling, single cell transcriptional responses and selection in vivo. This integration makes it possible to ask which molecular changes alter cellular programs and in which settings those changes confer a selective advantage. Applied to STING, SatSeq revealed distinct signaling states with similar metastatic consequences.

In chromosomally unstable cancers, chronic cytosolic DNA sensing can sustain STING-dependent inflammatory and stress programs that support metastasis while interferon responses become attenuated^16,18^. Here, metastatic fitness was poorly predicted by protein abundance and impairment of individual ligand-induced outputs. Cells carrying substitutions at metastasis-enriched positions already exhibited higher proliferation-associated and lower interferon transcriptional module scores in primary tumors, without conferring a general fitness advantage. These observations distinguish the cellular consequences of sequence variation from the context in which they become advantageous: altered cellular programs need not confer an immediate advantage and their association with fitness can depend on disease stage.

Mechanistic interrogation of the pro-metastatic STING variant, P13A, linked binding partner engagement to the signaling competence of assembled STING. Reduced ATP2A2 association accompanied accumulation of higher-order STING complexes and diminished IRF3 phosphorylation, despite preserved TBK1 phosphorylation. ATP2A2 depletion similarly reduced IRF3 phosphorylation and shifted wild-type STING toward the P13A complex distribution. These findings extend prior work linking ATP2A2 to STING activation and oligomerization^45^ by implicating its engagement in coupling assembled STING to productive IRF3 signaling. Assembly alone is therefore an insufficient measure of signaling competence, consistent with recent work on STING filament organization^48^. Whether altered complex composition, geometry or trafficking underlies this uncoupling remains unresolved. Here, selection identified a consequential mutation, and a regulatory contribution from an interacting partner was next revealed. SatSeq can therefore guide mechanistic discovery beyond the protein being mutagenized.

Temporal control of protein activity and turnover provides another dimension through which sequence variation can shape phenotype. K337R points to prolonged STING availability and tonic signaling, supported by elevated basal interferon-associated transcription and sustained responses to 2’3’-cGAMP. Reduced ubiquitin-C co-recovery with STING suggest altered post-translational control, given the known regulation of STING by ubiquitination- and SUMOylation^6,46,47^. The specific modification and its contribution to protein turnover remain to be established. Enhanced metastatic fitness was therefore compatible with both impaired interferon induction and persistent signaling. These states would be poorly described by a simple increase or decrease of STING activity. Their associated lung lesions also exhibited distinct tumor-cell and immune-cell cytokine-response programs. Reduced interferon induction and persistent interferon signaling could each compromise effective immune surveillance through different mechanisms, consistent with prior evidence linking chronic tumor interferon signaling to immune resistance^42^. Together, these findings connect convergent fitness outcomes to distinct regulatory properties and tissue-level responses.

Mapping genotype to phenotype also requires resolving how sequence variation changes the balance among the cellular programs controlled by a protein. STING illustrates this principle: interferon, NF-κB and unfolded protein responses depend on shared structural regions, yet individual residues within them show output-selective biases. Output-selective effects within shared signaling regions extend established distinctions between interferon-dependent and interferon-independent STING functions^26,49^. Signaling-sensitive residues at the transmembrane-cytosolic interface suggests that coupling between these regions helps coordinate pathway output. Metastasis-enriched positions near the modeled IRF3 autoinhibitory region nominate another candidate regulatory surface, distinct from STING’s C-terminal effector-recruitment region. These structural hypotheses require direct validation. The broader implication is that mapping pathway requirements and mapping *in vivo* fitness can reveal different aspects of the same protein’s regulatory architecture.

Engineered substitutions can serve as probes of regulatory states whose relevance may extend beyond the mutations themselves. Changes in binding partner availability, trafficking or post-translational control could engage similar states without altering coding sequence. For STING, effector coupling and signal persistence emerge as candidate points of intervention. Whether manipulating these properties can limit pro-metastatic functions of tumor-intrinsic STING while preserving antitumor immunity requires testing across tumor and immune cell types^21,50^. By incorporating biological selection into sequence-to-function mapping, SatSeq enables the discovery of protein regulatory states whose significance emerges in the tissues and disease processes in which they operate.

## Materials and Methods

### Cell culture

4T1 and EO771.lmb cell lines were purchased from the American Type Culture Collection and cultured in RPMI (4T1) or DMEM (EO771.lmb) and supplemented with 10% FBS in the presence of penicillin (50 U ml^−1^) and streptomycin (50 μg ml^−1^). Media for EO771.lmb cells was also supplemented with final concentration of 20mM HEPES. All cells were grown in a standard water-jacketed incubator with 5% CO_2_. All cells were found to be negative for mycoplasma upon repeated routine testing.

### STING KO and complement

STING was knocked out from 4T1 and EO771 cells using 3 pooled guides chosen from The Broad CRISPick for mouse STING. KO was achieved using sgRNA generated with the EnGen sgRNA Synthesis Kit, *S. pyogenes* (NEB E3322S) and Cas9 Nuclease NLS, *S. pyogenes* (NEB M0646M) on the Lonza 4D-Nucleofector system using the SF Cell Line 4D-Nucleofector X kit (Lonza V4XC-1032) and the CM-150 pulse code. KO was confirmed with western blot. STING was complemented back via lentivirus using our *SatSeq* expression vector (described in the “Library plasmid construction” section) under the EF1a promoter.

### Site Saturation Mutagenesis design and synthesis

Site Saturation mutagenesis library was purchased from Twist Biosciences. A double barcode was included in the 3’ UTR of each sequence. This barcode contains a known 16 nucleotide (nt) sequence to indicate which amino acid position was mutated, and a degenerate 16 nt barcode that acts as a unique molecular identifier (UMI) for each clone. A 10X capture sequence was included adjacent to the barcodes for variant identification by feature barcoding in 10X scRNAseq. The known barcodes were designed to have a minimum Levenstein distance of 3, 40-60% GC content, no runs of 4 nts or more, and no hairpins. The synthesized, barcoded STING DNA was flanked with BsmBI cut sites for insertion into the lentivector.

### Library plasmid construction

The mutagenesis system was separated into 2 plasmids, a minimal mutagenesis vector and a *SatSeq* expression vector. The mutagenesis vector contains the protein of interest and a DNA barcoding site. These are flanked by Type IIS cloning sites that allow the protein and barcode to be inserted into the expression vector via high-efficiency golden gate cloning strategies. TWIST bioscience synthesized saturation mutagenesis transcripts of STING. Each position of STING had known 3’ encoded DNA barcode generated from TWIST. After insertion into the *SatSeq* expression vector, an additional UMI was added.

### Library lentivirus production

To limit antiviral restriction during library production, lentivirus was produced in CRISPRed HEK293T to Disrupt Antiviral Response (CHEDAR) cells, which lack OAS1, PKR and LDLR ^51^. The cells were grown until 90% confluent in DMEM lacking Pen/Strep antibiotics. Lentivirus was generated using the 3^rd^ generation system and Lipofectamine 3000. To minimize recombination, we reduced the dosing of the plasmid library during transduction by 1/10 as previously published ^52^. Media was replaced after 6 hours. Lentivirus was harvested 48 hours after media replacement. It was passed through a 0.45um filter prior to aliquoting and freezing at −80C.

### Library transduction

4T1 or EO771.lmb STING KO cells were plated in 15cm dishes. On day of transfection, cells were 70% confluent. An MOI of 0.1 was used to infect cells with lentivirus. Polybrene was added at a final concentration of 10ug/mL along with lentivirus. Media was replaced after 18 hours. Blasticidin was added to the media at final concentration of 10ug/mL 36 hours post transfection and cells were passaged until non-transduced control cells died. 14 controls ^20,21,26,53,54^ (**Supplementary Data Table 1**) were transduced individually. REF and STOP were included in the library at 5% each, while the remaining 12 controls were combined and included at 1%. Stocks of the library were made and a new low passage vial was used for each experiment.

### Sequencing library preparation for Illumina sequencing

Genomic DNA was harvested from cells using DNeasy Blood & Tissue Kit (Quiagen 69506). Plasmid or genomic DNA containing the 10x capture sequence, known TWIST positional barcode, and clonal barcode were PCR amplified through a two-step process. The first PCR product was cleaned up using a Gel and PCR clean up kit (Macherey Nagel, 740609.50). 100ng of the cleaned-up PCR was used as input for the 2nd PCR. The primers for the 2nd PCR contained dual indexes for sequencing. Both PCRs were amplified with 15 cycles using KAPA HiFi HS RM (Roche 0000109579). The 2nd PCR was cleaned up using 0.8X/1X SPRIselect beads (Beckman Coulter, B23318). The final amplified DNA was 247bp. The library DNA concentration and quality were assessed by a qBit fluorometer and tapestation. The libraries were sequenced on a NovaSeqX with PE 2×100 cycles with 10M reads per sample.

### Illumina sequencing analysis

STING SatSeq libraries were mapped to read count matrices through a multi-stage process to ensure the highest resolution mutational calling possible. First we generate three databases to be queried using MMseqs2 ^55^: 1) 16mer spike-in control-specific variant barcodes, 2) the dictionary of 36mer unique clonal barcodes (16bp unique substitution barcode + 4bp spacer + 16bp positional barcode) detected by PacBio sequencing (see below), 3) 16mer predefined positional barcodes. Reads are then filtered to require the presence of the capture sequence (CGCTTTAAGGCCGGTCCTAGCAA) or its reverse complement. The capture sequence is used as a positional anchor to then retrieve the 36mer sequence representing a clonal and positional barcode. We then take these potential barcode sequences and first attempt to map the 16mer positional barcode to the spike-in control database, followed by the 36mer position/substitution barcode if the read is not yet mapped, finally followed by the position-only 16mer database for all leftover reads. MMSeqs2 is used to perform the nucleotide alignments using its “easy-search” pipeline by querying a given database with a FASTA file of all unique 16/36mers detected in the library, and to improve its specificity given that we are aligning technical sequences, the following non-default arguments were specified: --comp-bias-corr 0, --mask 0, --mask-profile 0, --min-aln-len 13 (or 30 for 36mers), -c 0.8, --strand 1, -k 6. Note that barcodes unable to be mapped to spike-ins or 36mer clonal barcodes, but were mapped with positional barcodes were annotated as having the substitution ‘X’ (placeholder for any non-reference amino acid). Regardless of whether a specific substitution could be resolved, we retain the 16mer clonal barcode as an identifier in downstream analyses. We finally take the sum of the number of reads containing each mapped sequence to form our distribution of read counts for every detected barcode

### PacBio preparation

DNA was prepared for sequencing using SMRTbell prep kit 3.0 (PN: 102-182-700) from PacBio as per manufactures protocol. The recommended starting concentration for the ABC process for amplicons <3kb is 3-10 ng/ul. Run with the following setting on: Detect and Resolve Heteroduplex Reads: Heteroduplexes are DNA molecules where the forward and reverse strands are not perfect reverse-complements. If the option is selected and heteroduplexes are detected, a consensus is called for each strand separately, and the sequence of both strands is output. Note: This option displays only if Adeno-Associated Virus, Full-length 16S rRNA Sequencing, <3kb Amplicons, or ≥3kb Amplicons are selected as the application.

### PacBio library processing

PacBio reads were aligned to a 1789-bp synthetic Sting1-barcode reference sequence spanning 465 bp upstream of the Sting1 start codon through the coding sequence, 36-bp barcode (represented by Ns), and an additional 130 bp past the barcode, including the 10x capture sequence GCTTTAAGGCCGGTCCTAGCAA (Sequence below, maybe should be included in extended material). Mapping was performed with minimap2 v2.28 ^56^ using settings for PacBio HiFi reads (-ax map-hifi) and reporting mismatches explicitly in the CIGAR string (--eqx). Aligned reads were filtered to retain only alignments that 1) had mapping quality 60, 2) had no bitwise flags other than 0, 16 (reverse-complement alignment), or 256 (secondary alignment), 3) covered the region from the Sting1 CDS through the 10x-adjacent sequence, 4) matched the expected 10x-adjacent sequence, and 5) had a distance of 45–79 bp between the Sting1 stop codon and the 10x-adjacent sequence, consistent with the expected 62-bp spacing. The CIGAR string of each retained alignment was analyzed to identify insertions, deletions, and nucleotide substitutions within the Sting1 coding region, which were then translated to amino acid changes. Alignments with more than two amino acid differences or with insertions/deletions totaling ≥6 bp were discarded. Reads whose amino acid calls corresponded to non-positional spike-in variants (WT, STOP, RRAA, RRDD, dCTT, or dUPR) were also removed.

From each retained read, the 36-bp variable barcode was recorded as the sequence immediately upstream of the 10x-adjacent constant sequence, excluding the 1-bp separator. For each unique barcode, a normalized entropy score was calculated from the distribution of observed amino acid mutations across reads with that barcode; for reads with two amino acid mutations, each mutation contributed half weight. The first 16 bases of the barcode were compared with the 32 expected TWIST barcode sequences, and the closest TWIST barcode was assigned by edit distance. If any observed mutation occurred at the amino acid position indicated by the closest TWIST barcode, the most frequent mutation at that position was used for the barcode-mutation mapping. Otherwise, if the normalized entropy score was <0.7, the most frequently observed mutation was used. Barcodes with tied best mutation calls were discarded unless the tied mutations occurred at the same amino acid position, in which case a positional barcode mapping was assigned with the mutant amino acid recorded as X, for example L56X. Each barcode mapping was given a score, defined as (the number of reads which agree with the mapping) *(1-normalized_entropy).

### Combining PacBio libraries

A barcode-mutation map was generated independently for each PacBio sequencing run, including two runs each for 4T1 and EO771.lmb cells, as well as plasmid sequencing runs. These maps were merged to generate a final barcode-mutation map for each cell line for use in assigning mutations to 10x cells. The merged maps were restricted to barcodes present in the plasmid PacBio map. When a barcode was also observed in one or both PacBio runs from the corresponding cell line, the cell-line-derived mutation call was prioritized. If the two cell line runs disagreed, the mutation call agreeing with the plasmid map was used when available; otherwise, the call with the higher score was used. When calls agreed on the mutated amino acid position but differed in the resulting amino acid, the mapping was recorded as positional, with the mutant amino acid represented as X. This procedure produced a barcode-to-mutation map for each of the two cell lines.

### Barcode mismatch correction using PacBio libraries

Long-read sequencing identified three major sources of barcode mismatch. PCR recombination during amplicon preparation generated the largest apparent source of discordance and could be mistaken for lentiviral template switching, so we filtered barcode-variant pairs against non-PCR-amplified whole-plasmid sequencing. Cloning-associated barcode-variant swapping was detected among approximately 20% of unique clones and was confirmed by Oxford Nanopore sequencing of individual plasmids. Finally, lentiviral recombination was strongly distance dependent, with substitution-barcode error rates decreasing from 20% for N-terminal substitutions (farthest from the 3’-UTR barcode) to less than 5% for C-terminal substitutions (**Extended Data Fig.1B).** We therefore filtered against non-amplified whole-plasmid sequencing and leveraged recurrent high-confidence mutation-barcode assignments across plasmid and transduced-cell libraries to reassign or exclude discordant pairs.

### STING protein assay with FACS

4T1 STING Library cells were grown along with REF and STOP controls. Cells were fixed with 4% PFA solution for 15 minutes at room temperature. Cells were washed x2 with PBS. Cells were blocked and permeabilized with solution containing 3%BSA, 0.2% Triton-100 in 1x PBS for 1 hour at room temperature. Cells were incubated with STING antibody (1:300 dilution in blocking buffer) rotating at 4C overnight. Cells were washed x3 with buffer containing 0.2% BSA, 0.05% Triton-100 in 1x PBS. Cells were incubated with CF488 secondary antibody (1:1000 dilution in blocking buffer) rotating 1hr at room temperature. Cells were washed x4 with wash buffer. The library was sorted based on REF and STOP populations on a BD Influx sorter. The majority of REF fell in the Up population and majority of STOP fell in the Down population. 3.5 million cells were collected for the up and down population. Genomic DNA was harvested from these cells along with 10M of stained STING library input cells. Genomic DNA was extracted according to the QIAamp DNA FFPE Advanced Kit (Qiagen 56604). Illumina sequencing libraries were prepared, sequenced, and analyzed as described in the “Illumina sequencing of libraries” section. The assay was performed in triplicate.

### FACS protein analysis

Libraries from FACS-sorted populations were processed into counts matrices as described in “Illumina sequencing analysis”. We then normalize the counts into reads per million (RPM) for each library using the following formula: 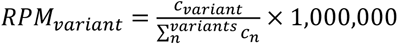, where *c* is the raw read count of a given variant. Variant RPMs were then collected across the Up and Down populations. To compare relative over/underabundance of variants we compute the log-ratio of RPM between Up and Down: log(*RPM_Up_* + 1) − log(*RPM_Down_* + 1).

### mSTING 3D Structure, molecular contact, and mutational stability prediction

We used Alphafold3 to generate a 3D structure of mouse STING ^57^ closely based on the solved cryo-EM structure of human STING ^44^. This allowed us to overlay the 3D structure with variant specific phenotypes even in unstructured residues.

We used ChimeraX (1.9) ^58^ to estimate the total number of inter- and intra-monomer bonds between all pairs of residues in our AlphaFold2 mSTING homodimer structure, and used the following functions and their default parameters: (1) for hydrogen bonds, the ‘hbonds’ function with a distance tolerance of 0.4 Å and an angle tolerance of 20°, (2) for polar and nonpolar interactions, the ‘contacts’ function with a center-center distance of 4 Å. To estimate additional bonds in mSTING tetrameric assembly, we used an alphafold3 model of 4 STING molecules, 2 TBK1 molecules and 2 IRF3 molecules in complex. We compared the structure of the predicted mouse tetramer to solved cryo-EM structures of human STING ^44,59^. Using our inferred bonds and their numbers at each residue we classified residues as inter or intra-molecular based on the majority bond type.

Using our AlphaFold model of mSTING dimer structure, we predicted ΔΔG of all single mutants using three different models, accessed via their respective webservers: (1) ThermoMPNN ^33^: [from https://neurosnap.ai/service/ThermoMPNN with options mode = single, Threshold = 100 kcal/mol, Distance = 5 Å, with both “Include Cysteine” and “Penalize” options checked, (2) ProteinMPNN-ddG ^34^: [from https://neurosnap.ai/service/ProteinMPNN-ddG with options Model = v_48_020, Number Repeats = 5, Seed = 123, (3) DeepDDG ^35^: from https://protein.org.cn/ddg.html with options Network model = DeepDDG and Mutation list = All possible mutations. Since different models output different metrics (ΔΔG°, log likelihood ratio etc), we changed the sign of predictions so that in **Extended Data Fig.3** putative deleterious mutations have negative scores in all plots, consistent with our FACS enrichment score.

In agreement with our measurements, substitutions in ligand-binding domain regions spanning residues 154-164 and 198-205 were predicted to be destabilizing and showed measured protein loss; and hydrophobic-to-charged substitutions were consistently unfavorable. However, the *in silico* models also predicted broad destabilizing effects throughout STING beyond prominent effects experimentally observed in the ligand-binding domain by SatSeq (**Extended Data Fig.3A-D**). Indeed, experimentally measured abundance did not greatly change across substitutions, indicating that predicted destabilization frequently did not translate into detectable protein loss in cells (**Extended Data Fig.3E-J**). Because predicted folding stability and cellular abundance are different quantities, this comparison identifies where structural predictions are insufficient to explain the cellular phenotype. At the level of individual substitutions, predicted stability correlated only weakly with measured abundance (R = 0.17, 0.14, and 0.18 respectively; all P < 0.001; Pearson correlations, two-sided tests; **Extended Data Fig. 3e-j**). However, this slightly improved when positional or substitutional effects were compared separately (R=0.18-0.39, all P < 0.001; **Extended Data Fig.3K-M**). SatSeq therefore provided experimentally resolved information beyond these predictions, revealing local abundance-sensitive regions within a protein otherwise broadly resilient to single-amino-acid substitution. This STING protein abundance map established an experimental baseline for distinguishing subsequent signaling, assembly and partner engagement phenotypes from protein loss.

### Mammalian STING sequence conservation analysis

Evolutionary sequence conservation of the STING amino acid sequence across *Mammalia* was determined by querying OrthoDB ^60^ for all available mammalian sequences of STING (orthogroup: 399134at40674). We then aligned the sequences using the MAFFT ^61^ web server (https://mafft.cbrc.jp/alignment/server/) with recommended settings. The conservation of STING was computed with respect to mSTING by collecting the percentage of species with a matching amino acid for all non-gapped positions along the *Mus musculus* sequence within the alignment.

### Bayesian mixed effects model of SatSeq readouts

To decompose SatSeq readouts into per position, per amino acid (AA) substitution, and their joint effects, we fit a pooled hierarchical Bayesian mixed effects model to FACS protein enrichment (STING, IFN, NFkB, ATF3) and tumor fitness (primary and metastatic) data. Specifically, we express each readout R(replicate, residue, mutant AA), with “replicate” indicating a biological replicate experiment (if replicates are absent, a fixed intercept), residue ∈ [1,378], and mutant AA being one of 20 AAs, as

R(replicate, residue, mutant AA) = Intercept(replicate) + P_add_ (residue) + M_add_ (WT AA, mutant AA) + P_int_ (residue) * M_int_ (WT AA, mutant AA) + residual, where (1) Intercept(replicate) is the replicate-specific fixed effect, (2) P_add_ (residue) is an AA substitution-independent effect for each residue (also called “additive positional weight”), (3) M_add_ (WT AA, mutant AA) is a residue position-independent effect for each AA substitution, (4) P_int_ (residue) and M_int_ (WT AA, mutant AA) represent per residue and per AA substitution interaction effects respectively so that their product models context-dependent effects where the impact of a specific mutant amino acid depends on the exact residue position. For these inferred parameters, we specify the prior distributions as

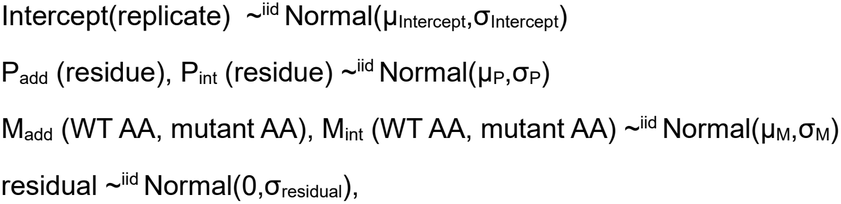

and the corresponding hyperprior distributions as

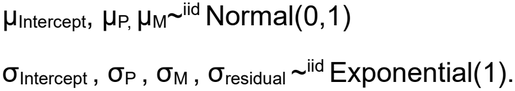

We implemented the Bayesian model inference in python (v. 3.11.5), using pymc (v. 5.10.1) and arviz (v. 0.16.1) packages ^62^. We sampled inferred parameters from approximated posteriors using the “Automatic Differentiation Variational Inference” (ADVI) method ^63^, with the convergence criterion being that the evidence lower bound (ELBO) loss function did not change by more than 0.1% if the number of iterations was doubled.

### scRNA-seq of STING library treated with cGAMP

4T1 or EO771.lmb cells were seeded in 10cm dishes so that they were at 70% confluency on day of treatment. On the day of treatment, media was replaced with media containing 100uM cGAMP or H2O. EO771.lmb cells were treated directly with media containing cGAMP. 4T1 cells were treated with cGAMP with Lipofectamine 3000 according to manufacture directions. The EO771.lmb cell library was treated for 8 hours and the 4T1 cell library was treated for 6 hours. Cells were trypsinized, washed with HBSS, passed through a 70uM filter, and counted with a hemocytometer before preparing for 10x Genomics Chromium scRNA-seq as described in the “scRNA-seq library preparation with custom feature modification” section.

### scRNA-seq library preparation with custom feature modification

The 10X Genomics Chromium platform was used to generate a targeted 20,000 single-cell GEMs per sample, loaded with an average initial cell viability of >80%. scRNA-seq libraries were prepared following the 10X Genomics user guide (Chromium GEM-X Single Cell 3’ v4 Gene Expression with Feature Barcoding technology for Cell Surface Protein User Guide; User guide: CG000732, 10X Genomics). This user guide was followed with the following exceptions. At step 2.2 2 uL of 2.2 SatSeq Capture oligo (10 uM) was spiked into 15 uL of Feature cDNA Primers 1. This primer works with Partial Read 1N primer in Feature cDNA Primers 1 to amplify the SatSeq barcode found inside the 3’ UTR of the SatSeq transgene and produces a DNA product of 135 bp. At step 2.3B the SPRIselect was increased to 2X due to the smaller length of the SatSeq DNA barcodes. At step 4.2 the Feature SI Primers 3 were replaced with 4.2 Read 1N and 4.2 Read2 SatSeq primers. SatSeq Barcode cDNA from step 2.2 lacks the TSO sequence so primer 4.2 Read2 SatSeq replaces the TSO primer with a SatSeq Capture sequence. We increased the input cDNA from 5 uL to 12.5 uL and increased the number of PCR cycles to 15 due to the low capture rate of Feature Barcodes. This produces a DNA product of 174 bp. At step 4.3 the SPRIselect reagent was increased to 1.6X due to the smaller length of the SatSeq DNA barcode. At step 4.4 the input cDNA was increased from 5ul to 10ul and the PCR cycles was increased to 15 due to the low capture rate of Feature barcodes. This produces a DNA product of 247bp. At step 4.5 the SPRIselect reagent was increased to 1.2X due to the smaller length of the SatSeq DNA barcode. Libraries were pooled at a ratio of 4:1 of transcripts to features and sequenced on a NovaSeqX (Illumina) with paired-end read flow cell. A minimum of 25,000 reads for transcripts and 5,000 reads for features was used. We used 90:10:10:90 cycles (Read1 – 90 cycles, i7 index – 10 cycles, i5 index – 10 cycles, Read2 – 90 cycles). Custom features were read from Read1 and 10x barcode and UMI were read from Read2.

### Differential gene expression analysis for cGAMP-stimulated single cell transcriptomics

For differential gene expression analysis of cGAMP-stimulated single cells, we used the MAST software ^64^. For each cGAMP-stimulated cell line we defined per STING position differential gene expression score as - log(FDR)*sign(coefficient), with FDR and coefficient for each gene extracted from MAST differential gene expression analysis between single cells with each positional STING variant and REF single cells using genes expressed in >20% of cells. Furthermore, to identify a concise set of STING-dependent genes for subsequent analyses, we used both cGAMP and H_2_O stimulated SatSeq libraries and calculated MAST differential gene expression for interaction of conditions (i.e., jointly cGAMP vs H_2_O and variant vs REF). We defined genes with FDR<0.5 in either cell line in this analysis which also had negative MAST coefficients for STOP vs REF cells in cGAMP-stimulated library as STING-dependent genes (n = 772 genes). To calculate IFN, UPR, and NFkB pathway specific STING-dependent response, we defined the pathway-specific single cell score as average cGAMP library MAST score of STING-dependent genes in each pathway gene set (see supplementary data for gene sets used). The MAST framework was implemented using the MAST (v.1.36.0) package in R (v.4.5.2).

### XGBoost analysis of cGAMP stimulated single cell transcriptomics

To identify loss of function (LOF) STING variants from cGAMP-stimulated single cell transcriptomics, we implemented an XGBoost binary classifier. For each cell line, we trained a logistic regression-based binary classifier on transcriptomics from REF (positive class, n = 1806 cells in 4T1 and n = 1511 cells in EO771 library) and STOP (negative class, n = 1280 cells in 4T1 and n = 923 cells in EO771 library) single cells, using an 80/10/10 stratified split for training, evaluation, and test sets, respectively and with parameters learning rate = 0.05, number of trees = 128, maximum depth = 4, optimized by a grid search. The trained model (test AUC = 0.91 in 4T1 and 0.90 in EO771 cell line) was applied to predict the per cell class (“STOP-like” or “REF-like” in **fig S5C-D**) for other STING variants from their transcriptomics, so that variant positions with a larger fraction of cells classified as “STOP-like” than “REF-like” could be predicted to be LOF. The XGBoost framework was implemented in python (v. 3.14.2) using the xgboost (v. 3.2.0) package.

### Library FACS with dual reporter or ATF3 staining

Dual reporter: A single plasmid dual fluorescent reporter was constructed containing 6x NFkB consensus sequences to drive DsRed fluorescent protein and 6x ISRE to drive ZsGreen fluorescent protein. The reporter was lentivirally transduced into 4T1ΔSTING cells, then the library was transduced as described in “Library transduction.” Library, REF and STOP control cells were plated in 10cm dishes. Once they were 60% confluent, either H2O or cGAMP was added with lipofectamine 3000 at a final concentration of 100uM. 18 hours later the cells were sorted on a BD Influx sorter. The majority of REF fell in the Up population and majority of STOP fell in the Down population. At least 1M cells were collected in the Up and Down populations. Genomic DNA was extracted according to the DNeasy Blood & Tissue Kit (Qiagen 69506). Illumina sequencing libraries were prepared, sequenced, and analyzed as described in the “Illumina sequencing of libraries” section. The assay was performed in triplicate.

ATF3: 4T1 cells were prepared as described in the “STING protein assay with FACS” section with the following change. Cells were incubated with ATF3 antibody 1:1000 dilution in blocking buffer. Data was analyzed as described in the “FACS protein analysis” section.

### Combining scRNA-seq and FACS LOF calls

For each STING amino acid position, we calculated activity scores that quantify its relative impact on interferon, NF-κB and the unfolded protein response (ATF3) signaling downstream of STING. Interferon and NF-κB effects were highly concordant across 4T1 and E0771.lmb models, and unfolded protein response effects showed moderate concordance (R = 0.922, 0.901 and 0.506, respectively; **Extended Data Fig.5B**), suggesting greater model-dependent contextual differences related to stress signaling. Individual pathway reporter readouts on FACS correlated with corresponding single-cell pathway scores (R = 0.402, 0.260 and 0.318, respectively; **Extended Data Fig.5A**), supporting integration of the two modalities for loss-of-function (LOF) calling. Combining FACS enrichment and single cell pathway score data, we called LOF variants per pathway across cell lines which satisfy either of the two rules: (1) single cell pathway score is less than 1SD below the mean in either cell line and with same sign across cell lines and with FACS additive positional weight less than -1SD or (2) FACS additive positional weight less than -2SD. We used the integrated LOF calls for subsequent analyses because they combined endogenous transcriptional responses with pathway-specific measurements.

### Individual variants treated with cGAMP qPCR

Pooled variants at single amino acid positions were lentivirally transduced into 4T1ΔSTING cells. After antibiotic selection was complete, cells were plated in 24 well plates. When cells were 70% confluent, they were treated with 100uM cGAMP or H20 for 6 hours using Lipofectamine 300. Then cells were washed with PBS and RNAprotect was added. Cells in RNAprotect were stored in -20C until RNA extraction. RNA was extracted using the Monarch Total RNA Miniprep Kit (NEB T2010S) according to manufacture instructions. cDNA was made according to manufacture instructions using LunaScript RT SuperMix kit (NEB 76559-410). qPCR was performed using Luna® Universal qPCR Master Mix (NEB M3003X) on the BioRad CFX Opus 384. 4 technical replicates were performed per sample and 3 biological replicates were performed.

### Variant validation with Dual Reporter and flow cytometry

The individual pooled position STING variants were lentivirally transduced into 4T1ΔSTING cells expressing the dual reporter. After selection was complete, cells were plated in 24-well plates. Once they were 60% confluent, either H2O or cGAMP was added to the cells with lipofectamine 3000 at a final concentration of 100uM. 18 hours later the cells were analyzed by flow cytometry on a BD FACSCelesta™ Cell Analyzer. At least 5,000 cells were analyzed per sample and assay was performed at least twice.

### *In vivo* mouse metastasis assays

Animal experiments were performed in accordance with protocols approved by the Weill Cornell Institutional Animal Care and Use Committee. For metastasis experiments relying on the tumor burden or lung surface metastasis number, the animal numbers were estimated based on previous experience with these models. For *in vivo* experiments, animals were randomly assigned to different groups. Investigators were not blinded to group allocation. For tail-vein injections, 5 × 10^4^ 4T1 or 2.5 × 10^5^ EO771.LMB were injected into the tail-vein of 6–7-week-old BALB/c or C57BL/6 female mice, respectively. Euthanasia was performed on 14 days. Lungs were perfused and fixed with 4% paraformaldehyde. The surface lung metastases were assessed qualitatively by direct visual examination and with routine H&E staining. For 4T1 orthotopic tumor implantation, 2.5 × 10^5^ 4T1 cells in 50μl of PBS were mixed 1:1 with Matrigel (BD Biosciences) and injected into the fourth mammary fat pad. For EO771.LMB orthotopic tumor implantation, 2.5 × 10^5^ EO771.LMB cells in 50μl of Hanks’ Balanced Salt Solution were implanted. Only one tumor was implanted per animal. Primary tumors were surgically excised on day 7 (4T1) or day 14 (EO771.LMB) after implantation and metastatic dissemination was assessed through quantification of surface lung metastases upon euthanasia on day 21 (4T1) or day 43 (EO771.lmb).

Tail-vein injections: 5 × 10^4 4T1 or 2.5 × 10^5 EO771.LMB cells were injected into the tail-vein of 6–8-week-old BALB/c female mice. Euthanasia was performed on day 14. Lungs were perfused with 1x PBS (Corning) and injected with Low Melt Agarose gel, then fixed with 4% paraformaldehyde. The surface lung metastases were assessed qualitatively by direct visual examination and paired with routine H&E staining.

Survival curves: 5 × 10^4 4T1 cells were injected into the tail-vein of 6-8 week old BALB/c female mice. The number of animals injected was based on a power analysis based on mean number of surface lung metastases from prior experiments between P13A and REF. This indicated that 17 mice should be injected per condition, we injected 20 mice per condition. Mice were monitored, and deaths and euthanasia at humane endpoints were recorded in accordance with the approved protocol.

### Extraction of genomic DNA from mouse lungs

After lung collection, tissues were suspended in 180µL ATL Buffer + 20µL Proteinase K per 15mg of Lung and transferred to a Gentle MACS Octo Dissociator with heaters (no. 30-096-427, 37 °C) for further mechanical dissociation (Program RNA_01). DNA was then extracted from homogenized lungs using Qiagen DNeasy Blood & Tissue Kit according to manufacturer’s protocol for Total DNA extraction from animal tissues.

### Bulk sequencing from mouse assays analysis

Read counts matrices from EO771.LMB and 4T1 SatSeq libraries were processed as described in “Illumina Sequencing Analysis”. Following a similar procedure as (Kemble et al., 2020), we compute fitness with respect to the abundance of REF variants within each setting. First, we filter position/variant barcode pairs with less than 8 transcripts detected in either the initial population or a given experimental population to retain only high confidence measurements. Next, we filter out REF variants that have an initial-to-treatment log-ratio outside of 1.5x the inter-quartile range of REF log-ratios to remove under sampled/oversampled REF barcodes. Finally, we compute relative fitness with respect to median WT frequency for each position/variant barcode pair per mouse: *F* = (log (*c_final_*/*C_REF,final_*) − log (*c_initial_*/*C_REF,initial_*))/*dt* , where *c_final_* and *c_intial_* are the counts for the given variant at the experimental and initial populations, and *C_REF_*_,*final*_/*C_REF_*_,*initial*_ represent the respective total count of REF in the experimental and initial populations ^65^. Finally, we test for non-neutral fitness by generating a bootstrapped distribution of fitness (n=2,500), where observed fitnesses are set to 0 if the 95% bootstrapped confidence interval for fitness contains zero.

### STING mutation antigenicity prediction

We predicted class I major histocompatibility complex (MHC) affinity of STING-derived peptides using MHCflurry software ^66^ to estimate antigenicity of STING variants. For each STING mutation, following previous antigenicity prediction methods ^67,68^, we compared the affinity of the MHCflurry-predicted strongest binding peptide-MHC pair (K_D_^mutant^) among all 8-11 AA long mutant STING-derived peptides containing the mutated residue and all possible MHC alleles (for 4T1 cell line: H-2D^d^, H-2K^d^, and H-2L^d^ and for EO771 cell line: H-2K^b^, H-2D^b^) to the affinity of the corresponding REF-derived peptide (K_D_^REF^) to its strongest-binding MHC allele selected from the same allele set. Using this, the antigenicity of the STING mutant is then defined as ln(K_D_^REF^/K_D_^mutant^). Antigenicity of STING mutants were correlated across cell lines (**fig S6O**). The MHCflurry framework was implemented in python (v. 3.10.13) using the mhcflurry (v. 2.1.5) package.

### Growth, preparation, and dissociation of murine tumors for scRNA-seq

Animal experiments were performed in accordance with protocols approved by the Weill Cornell Institutional Animal Care and Use Committee. For 10x scRNA-seq of primary tumors, STING libraries expressed in 4T1 and EO771.LMB cells were prepared and injected as described above for orthotopic tumor injection. Primary tumors were resected under sterile conditions 14d after orthotopic implantation. The entire tumor was immediately placed in RPMI medium on ice and dissociated using both mechanical and enzymatic digestion (Mouse Tumor Dissociation Kit no. 130-096-730, Miltenyi Biotec), generally within 1 h of surgical resection. Tissues were minced with a razor blade in the Miltenyi enzyme mix according to the manufacturer’s specifications and transferred to a Gentle MACS Octo Dissociator with heaters (no. 30-096-427, 37 °C) for further mechanical dissociation. Upon dissociation, cell suspensions were passed through a 70µm filter and washed twice with FACS buffer (2% heat-inactivated FBS, 1 mM EDTA and Pen/Strep in PBS without Ca or Mg). The remaining cell suspensions were subsequently flow sorted with a BD FACSAria II cell sorter fitted with a 100-µm nozzle to enrich for viable, single cells according to forward and side scattering, and DAPI exclusion. Cells were sorted directly into RPMI medium with 10% FBS, washed three times and re-suspended in PBS with 0.04% BSA for single-cell encapsulation. Final cell concentrations were determined with a hemocytometer. The cells were then prepared as described in the section “scRNA-seq library preparation with custom feature modification” section.

### Hotspot analysis of tumor single cell transcriptomics

We performed Hotspot ^41^ analysis for identifying informative genes and gene co-expression modules from single cell transcriptomics of tumor SatSeq library in python (v. 3.14.2) using hotspotsc (v. 1.1.3) package. For this purpose, to focus on STING-dependent effects, we subset the 4T1 tumor transcriptomic data to STING-dependent genes (defined by the cutoff FDR<0.5 in either 4T1 or EO771 MAST coefficient between STOP and REF and cGAMP and H_2_O stimulated cells in gene expression analysis described above) with non-zero variance (n = 1866 genes) and excluded cells for which the barcode could not be mapped to a unique STING variant (remaining n = 70803 cells included). We used the default options of model=’danb’ (applied on raw counts data), weighted_graph=False, n_neighbors=30, and clustered n=500 genes with highest Z-scores (**Extended Data Fig.8**) with significant (FDR < 0.05) lineage autocorrelation into three modules using options min_gene_threshold=64, core_only=True and calculated their aggregate module scores for each cell using the function calculate_module_scores(). For each module, we ranked genes by their Z-score, performed enrichment analysis of the ranked list for 50 mouse Hallmark gene sets downloaded from https://www.gsea-msigdb.org/gsea/msigdb/mouse/genesets.jsp?collection=MH with Enrichr ^69^ algorithm implemented in gseapy (v. 1.1.11) package, and plotted **Fig. 3i** showing gene sets with adjusted *P*-value < 10^-5^ in at least one module. All UMAPS were plotted using scanpy (v. 1.12) ^70^.

### SDS Page and Western Blot

4T1 cells were plated in a 24 well plate. Once they reached 70% confluency, cGAMP was added at a final concentration of 100ug/ml with lipofectamine 3000. Cells were trysanized and washed with PBS x1 then stored in the −80C freezer until use. Cells were lysed for 20 minutes on ice with RIPA buffer containing x1 Halt protease and phosphatase inhibitors. Lysates were cleared by centrifugation at 18000xg for 10 minutes. Total protein was quantified with through a DC protein kit. Lysates were normalized and LDS loading dye and DTT was added to a final concentration of 50mM. Cells were heated to 70C for 10 minutes prior to loading on NuPAGE Bis-Tris 4-12 % gels (ThermoFisher Scientific NP0323BOX) and run with 1X NuPAGE MOPS SDS Running Buffer (ThermoFisher Scientific NP0001). Semidry transfer was performed onto PVDF membrane with NuPAGE Transfer Buffer (ThermoFisher Scientific NP00061). Membranes were blocked with 1% BSA in TBS-T for 10 minutes prior to adding 1:1000 primary antibodies and incubating overnight at 4C. Blots were washed with TBS-T x3 then HRP secondary antibodies at 1:5000 in blocking buffer was added for 1 hour at room temperature. Blots were washed x3. Blots were imaged on an Azure Biosystems 300 imager.

### Statistical test for epistasis between ATP2A2 and P13A

Two-sided t-tests of model coefficients from a 2×2 factorial ordinary least-squares model, using pooled residual variance across the four conditions at each time point.

The factorial ordinary least-squares model for each time point is:

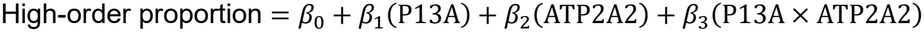

We then performed a two-sided Student’s t-test against 0, using the residual degrees of freedom from the factorial model.

### Blue Native Page and Western blot

4T1 cells were plated in a 24 well plate. Once they reached 70% confluency, cGAMP was added at a final concentration of 100ug/ml with lipofectamine 3000. At indicated timepoints, cells were washed with PBS and lysed in buffer containing 20mM HEPES pH 7.4, 25mM NaCl, 10% glycerol, 1% Triton X-100 and 1x protease and phosphatase inhibitor. Cells were lysed on ice for 20 minutes and lysates cleared by centrifugation at 18000xg for 10 minutes. Lysates were normalized to each other using a DC protein assay. 1x NativePAGE loading buffer was added and samples were loaded onto a NativePAGE™ Bis-Tris 3 to 12% gel (ThermoFisher Scientific BN1003BOX) and run according to manufacture instructions. Gels were run with 1X dark blue cathode buffer for 20 minutes at 80V. Then the dark blue cathode buffer was exchanged for 1X light blue cathode buffer and gel was run at 150V until dye front reached 1cm before the bottom of the gel. Wet transfer was performed at 25V for 90 overnight at 4C. Blocking, antibody additions, and imaging was performed as described above.

### Co-Immunoprecipitation

3.5M cells were lysed in 550ul of cold co-IP lysis/wash buffer (20 mM Tris-HCl pH 7.5, 150 mM NaCl, 0.5% NP-40 + 1x protease/phosphatase inhibitor) on ice for 20 min and cleared by centrifugation at 20,000 × *g* for 10 minutes. Total protein was normalized using a DC protein assay. 5% of lysate was saved as input. 10ul of ChromoTek V5-Trap® Magnetic Agarose beads (Proteintech v5tma) were added to each sample. Samples were rotated at 4C for 2 hours, then beads were washed x3 with cold wash buffer with one tube change and one a final wash with 10mM cold HEPES pH 7.4. Protein was eluted with 100ul 1x LSD sample buffer. Samples were heated at 70C for 10 minutes prior to analysis by western blot as described above.

### Proteomics - Sample Preparation and TMTpro Labeling

Tandem mass tag (TMT) -based analysis was conducted on immunoprecipitated samples. Eluates (in 1 % SDS) underwent disulfide bond reduction with 5 mM TCEP (C4706, Sigma-Aldrich) at room temperature for 10 minutes, followed by alkylation with 25 mM iodoacetamide (I1149, Sigma-Aldrich) at room temperature for 20 minutes. A buffer clean-up step using SP3 paramagnetic beads was performed before protease digestion^69^. Samples were resuspended in 100 mM EPPS pH 8.5 and digested at 37 °C for 6 hours with 0.5 μg of Trypsin. Digests, separated from the beads, were then labeled with TMTpro, and labeling efficiency was monitored on a small aliquot (1 μl). TMTpro reaction was quenched by adding 4 μl of 50% hydroxylamine (438227, Sigma-Aldrich) and allowing the reaction to proceed for 5 min to quench unreacted TMTpro in each sample, then vortexed and spun down. Next, the TMTpro-labelled samples were pooled together at a 1:1 ratio, vacuum centrifuged to near dryness, desalted via StageTip, dried again a vacuum centrifugation, and reconstituted in 5% acetonitrile, 1% formic acid for LC-MS/MS processing.

### Proteomics - Proteomics Analysis

Mass spectrometry data were acquired using an Orbitrap Eclipse Tribrid mass spectrometer (Thermo Fisher Scientific, San Jose, CA) connected to an UltiMate 3000 RSLCnano UHPLC (Thermo Fisher Scientific, San Jose, CA). Peptides were separated on a 100 μm inner diameter microcapillary column packed in-house with ∼ 30 cm of HALO Peptide ES-C18 resin (2.7 μm, 160 Å, Advanced Materials Technology, Wilmington, DE) with an acetonitrile gradient (ACN, 0.1% FA) over a 125-minute run at ∼400 nL/min. Each analysis used the FAIMS Pro Interface (using previously optimized 3 CV parameters for TMTpro-labeled peptides^71^ to reduce ion interference. The scan sequence began with an MS^1^ spectrum (Orbitrap analysis; resolution 120,000 at 200 Th; mass range 375-1500 m/z; automatic gain control (AGC) target 4×10^5^; maximum injection time 50 ms). Precursors for MS^2^ analysis were selected using a 1.25 s/CV cycle type (FAIMS, CV = -40/-60/-80). MS^2^ analysis consisted of high-energy collision-induced dissociation (HCD) (Orbitrap analysis; resolution 50,000 at 200 Th; isolation window 0.5 Th; normalized collision energy (NCE) 38; AGC 2×10^5^; maximum injection time 172 ms). Monoisotopic peak assignment was used, and previously interrogated precursors were excluded using a dynamic window (150 s ± 15 ppm).

### Proteomics - Data Analysis

Mass spectra were processed using a Comet-based (2020.01 rev. 4) software pipeline^72^. Spectra were first converted to mzXML, and monoisotopic peaks were reassigned using Monocle software^73^. Tandem mass spectrometry spectra were matched with peptide sequences using a composite sequence database, including the Mouse Reference Proteome (2024-05—SwissProt and TrEMBL entries, encompassing canonical and isoform sequences), with contaminants, sorted by length, and reverse decoy sequences appended. Searches were performed with a 50-ppm precursor ion tolerance using trypsin, allowing up to two miscleavages. The minimum and maximum peptide lengths for analysis were set to 7 and 63 residues, respectively. The recommended product ion parameters for high-resolution were used (0.02 tolerance, 0.0 offset (mono masses), theoretical fragment ions = 0). TMTpro tags on lysine residues and peptide N-termini (+304.207 Da) and carbamidomethylation of cysteine residues (+57.021 Da) were set as static modifications, while oxidation of methionine residues (+15.995 Da) was set as a variable modification. Peptide-spectrum matches (PSMs)were adjusted to a 1% false discovery rate (FDR)^74^. PSM filtering was performed using a linear discriminant analysis^75^, while considering the following parameters: Comet log-expect, different sequence delta Comet log-expect, missed cleavages, peptide length, charge state, precursor mass accuracy, and fraction of ions matched. For protein-level comparisons, PSMs were identified, quantified, and collapsed to a peptide-level FDR of 1% and then collapsed further to a final protein-level FDR of 1%^76^. The principles of parsimony were applied to generate the smallest set of proteins required to account for all observed peptides. For TMTpro-based reporter ion quantitation, the summed signal-to-noise ratio for each TMTpro channel was first extracted based on the closest matching centroid to the expected mass of the TMTpro reporter ion (integration tolerance, 0.003 Da). Isotopic impurities of the different TMTpro reagents provided by the manufacturer’s specifications were used to adjust reporter ion intensities. Proteins were quantified by summing reporter ion signal-to-noise measurements across all matching PSMs, resulting in a ‘summed signal-to-noise’ measurement. PSMs with poor quality, isolation specificity <0.8, or a TMT reporter summed signal-to-noise ratio <160 were excluded from quantification. Protein quantification values were exported for further analysis in Microsoft Excel.

### Preparation of lung metastasis from individual variants for 10x scRNA-seq

4T1 cells expressing REF, STOP, P13A, and K337R were individually injected via the tail vein of 3 mice per group as described in the “*In vivo* mouse metastasis assays” section. On day 14 the mice were euthanized, lungs were perfused with 10mL of PBS, and a lobe containing visible metastasis from 2 mice in each condition was collected. gentleMACS C Tubes were used to obtain viable single cells. Red blood cells were lysed with RBC lysis buffer. Cells were counted and assessed for viability. 20,000 cells were run per sample. Cells were prepared and sequenced according to 10X Genomics user guide (Chromium GEM-X Single Cell 3’ v4 Gene Expression with Feature Barcoding technology for Cell Surface Protein User Guide; User guide: CG000732, 10X Genomics).

### 10x Satseq sample processing of individual variant lung metastasis

Each 10x satseq dataset was mapped with cellranger 8.0.1, with a command of the form: cellranger count --id=$sample --libraries=$sample.csv --create-bam=true --localcores=20 --localmem=128 --transcriptome=refdata-gex-mm10-2020-A --feature-ref=twist_mSTING_full_feature_ref_v2.csv --check-library-compatibility=false where the $sample.csv file has two rows; one for the gene expression fastqs (library_type=”Gene Expression”), and one for the barcode fastqs (library_type=”Custom”). The twist_mSTING_full_feature_ref_v2.csv file lists the expected barcode sequence for each of the 392 TWIST variants (Supplementary Materials).

The unfiltered cellranger output was loaded into python using scanpy (read_10x_h5ad). Redundant gene instances (n = 38) were collapsed by summing their cumulative molecule counts. The AnnData object initially had a row for each cell, and column for every gene and every TWIST variant. We reorganized the AnnData object, so that the main matrix represents gene expression, and barcode counts are stored in auxiliary .obsm matrices. The library size for each cell is then the sum of gene expression values (molecule counts). We then removed low-quality cells. For each sample we analyzed a histogram of library size across cells, and chose the local minimum between the low-count and higher-count cell populations. Cells below the sample-specific cutoff are removed. We also removed: 1) cells with mtRNA content > 20%, 2) cells where (read_count/UMI_count) is less than 5 standard deviations from the sample average and 3) cells with low complexity libraries (in which detected molecules align to a small subset of genes determined by at least 0.4X standard deviations from a linear fit). We computed a normalized counts matrix by dividing the expression level of each gene by the cell’s total library size and then scaling by a constant of 10,000. This matrix was then log-normalized according to: log(*x*) = *log*+,(*x* + 0.1) − *log*+,(0.1).

We then examined the barcode counts to get an initial positional variant call. For each cell we computed the normalized entropy in the number of reads mapped to each TWIST barcode. If there is at least one mapped TWIST barcode, the normalized entropy is < 0.7, and there is not a tie for the most frequently-mapped barcode, then we set the initial variant call to the corresponding mutation. Note that this only gives the position of the Sting1 mutation, and only uses the first 16-bp of the custom satseq barcode.

To make use of the full 36-bp barcode and the barcode-mutation map generated from PacBio data, we performed additional processing of the .bam output from cellranger. The .bam file contains assignments of barcode reads to cell IDs. We extracted the reads and cell IDs from the .bam file, and used bowtie2 (2.5.1) to align these reads to a short barcode template reference sequence*. Then, we used ‘samtools consensus’ (samtools v1.13) to combine the alignments from each cell into a consensus alignment, from which the 36-bp barcode can be inferred. We then loaded this consensus barcode into our AnnData object, and compared it to the barcodes in the barcode-mutation map. When there was not an exact match, we used mmseqs2 to get the closest mapping between the consensus barcode and the PacBio map barcodes (mmseqs easy-search --strand 1 --comp-bias-corr 0 --mask 0 --mask-profile 0 --min-aln-len 30 -c 0.8 -k 6 --search-type 3); this requires minimum 30-bp alignment and 80% coverage. We rejected any alignment with edit distance > 7. In most cases (>95%), there was only a single alignment to the barcode sequence, and we assigned the cell to the corresponding Sting1 mutation. Otherwise, we chose the variant whose barcode has the higher score in the PacBio map, or in case of a tie, the variant that matches the initial positional variant assigned through cellranger reference counts.

For analysis in this paper using only the positional variant, we collapsed the assigned variant to its Sting1 position, by changing the resulting amino acid to an X. We always used the variant called from the 36-bp barcode, except when this method failed to identify a variant. In those cases, if available, we used the variant called by processing cellranger barcode read counts.

### Individual variant lung metastasis 10x data analysis

10x sequences were aligned with cellranger (8.0.1) with a command of the form: cellranger count --sample=$sample --id=$sample --create-bam=true --transcriptome=refdata-gex-mm10-2020-A --fastqs=$sample_dir. The unfiltered output was loaded into python, with the largely same filters applied as the satseq 10x data. However, a different size filtering algorithm was used: cells were ranked by library size in descending order. We then computed the first and second derivative of the normalized sum of this array (based on average of a 100-cell rolling window) and identified the inflection point, or first instance in which the second derivative is zero. All cells with a library size less than 0.9X the inflection point were discarded. We also used a mtRNA-seq cutoff of 0.1, and for the coverage filter, removed cells where cells where (read_count/UMI_count) is less than 3 standard deviations from the sample average. Filtering steps were performed on each sample individually, and then the data sets were merged.

Potential doublets were identified with scDblFinder 1.26.2, using the “samples” argument to identify each sample, and also using the clusters=TRUE argument (recommended for data sets with clear clusters). We removed all cells (7.1%) identified as doublets with this method.

We used scanpy.pp.pca to compute principal components, scanpy.pp.neighbors(sc.pp.neighbors (n_pcs=26, n_neighbors=30), and sc.tl.leiden(resolution=1.5) to classify the cells into 32 clusters.

We then used CellAssign (0.99.21) to infer cell types in the data, using a set of marker genes tuned to the lung microenvironment^77^, as well as 4T1 tumor cell markers^16^. We then refined cell type assignments on the cluster level. 14 of the clusters were labelled as ‘unambiguous’, based on having a low entropy in cell type assignments (< 0.7), and high fraction of cell assigned (> 0.85). All cells in these clusters were given the assignment of their main cell type. Other clusters were visually inspected, and a decision was made as to which cell type assignment(s) should be applied to that cluster. For 13 clusters, we chose a list of cell types that had significant presence in the cluster, and assigned each cell based on its highest probability assigned by cellAssign from that list.

### MAST / GSEA analysis

We used MAST (v 1.28.0) within each cell type to search for differentially expressed genes between pairwise combinations of variants (REF, STOP, P13, K337). MAST was run with the number of expressed genes used as a covariate. Each gene was then scored as -log10(MAST_FDR)*logFC; these scores were input into GSEA PreRanked, using a set of selected pathways (pathways_for_GSEA.gmt), to get a normalized enrichment score and FDR value for each pathway.

### MILO analysis

To examine differential abundance, we re-ran scanpy.pp.neighbors algorithm with n_neighbors=100. We used the MILO package (v2.0.0^78^), and imported the scanpy distances matrix (computed by the neighbors function), as well as the 26 top principal components, to be used in the MILO makeNhoods function (prop=0.2, k=100, d=26, refined=TRUE). We then used testNhoods on each pairwise combination of variants (REF, STOP, P13, K337) to get a logFC, p-value, and FDR value for the differential abundance between the two variants at each neighborhood.

For each cell type and each variant of interest, P13 or K337, we calculated a variant-specific shift in neighborhood abundance relative to REF as ΔVAR = logFCVAR vs STOP − logFCREF vs. Outlier thresholds were defined separately for each cell type and variant using a robust spread estimate, s, equal to the smaller of the upper and lower percentile distances from the median: s = min(Q97.5 − Q50, Q50 − Q2.75). Neighborhoods with ΔVAR > Q50 + 2s were classified as upward outliers, and neighborhoods with ΔVAR < Q50 − 2s were classified as downward outliers.

We then ran MAST for each cell type and variant, comparing upward outliers to other cells, restricting the analysis to cells from the variant. MAST was run similarly as the above section, and results were similarly sent to GSEA to find enriched pathways.

### Immune Response Enrichment Analysis (IREA)

For each immune cell type in the lung metastases single cell transcriptomic data, differential gene expression between P13 or K337 cells and REF cells were performed as before using the MAST hurdle model, retaining genes expressed in >20% of cells. For each gene, a signed enrichment score was computed as tanh(0.01 × (−log₁₀(FDR) × sign(logFC))). This transformation compresses the statistic into the interval (−1, 1) which is required for input to the Immune Response Enrichment Analysis (IREA) webserver (immune-dictionary.org; ^43^), and also produces similar variance and distribution of differential gene scores as same in the example input provided in the webserver. We exported per cell type differential gene expression scores as input to the IREA webserver and used the default value of the parameter “Gene Diff Cutoff” of 0.25. IREA tests for enrichment of each cytokine signature and polarization state from the Immune Dictionary against the gene differential expression scores, returning an enrichment score (ES) and adjusted p-value per cytokine per cell type. For Figure 4H, cell types were retained if at least one cytokine reached padj < 0.01 and |ES| > 0.045 in any condition, and cytokines were then retained if they reached padj < 0.01 and |ES| > 0.02 within those cell types.

## AI Disclosure

During manuscript preparation, the authors used ChatGPT (OpenAI) and Claude (Anthropic) to assist with manuscript editing and improve clarity, organization and readability. All AI-assisted content was critically reviewed and revised by the authors, who take full responsibility for the accuracy and integrity of the final manuscript.

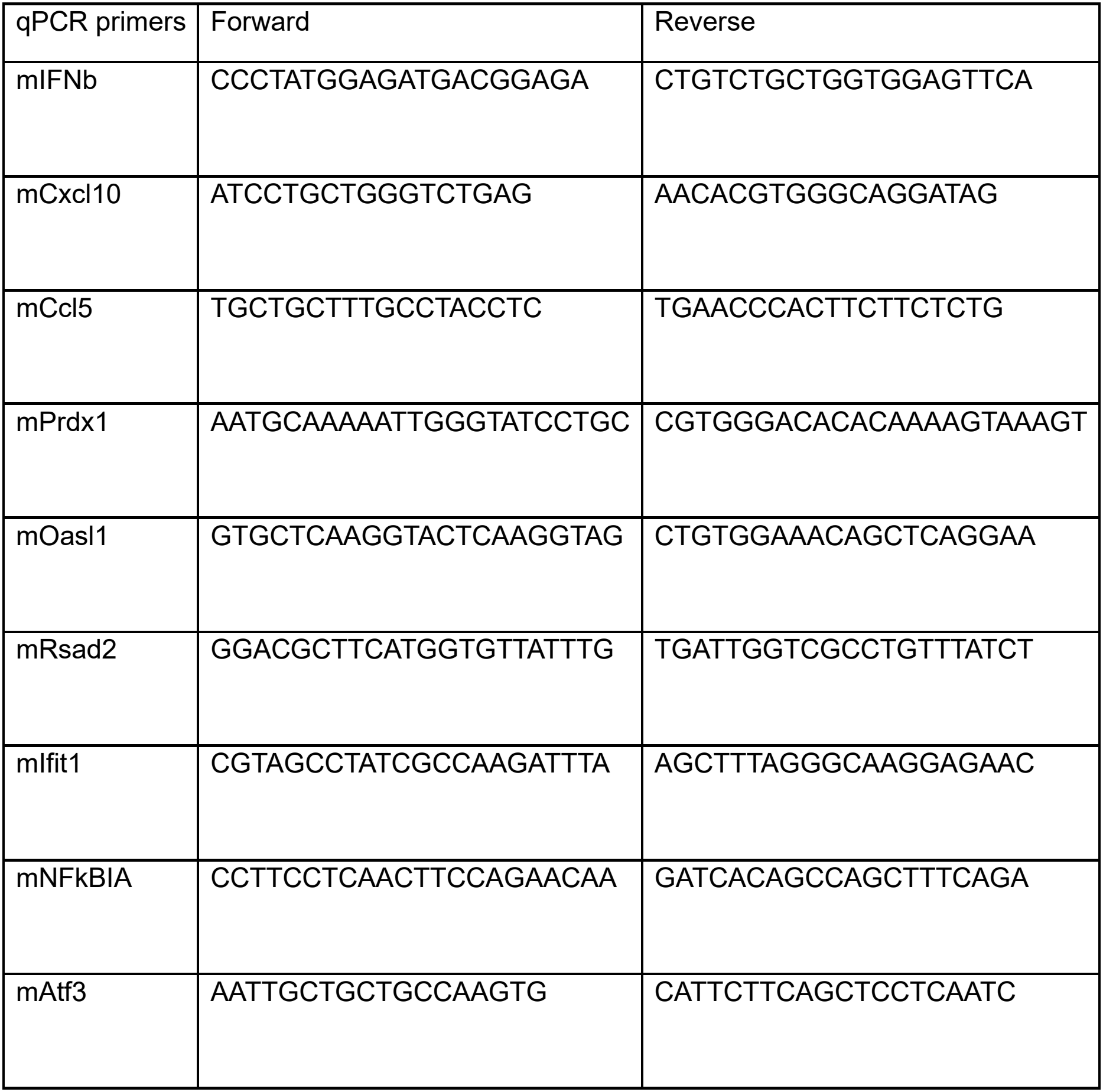

RNP sgRNA

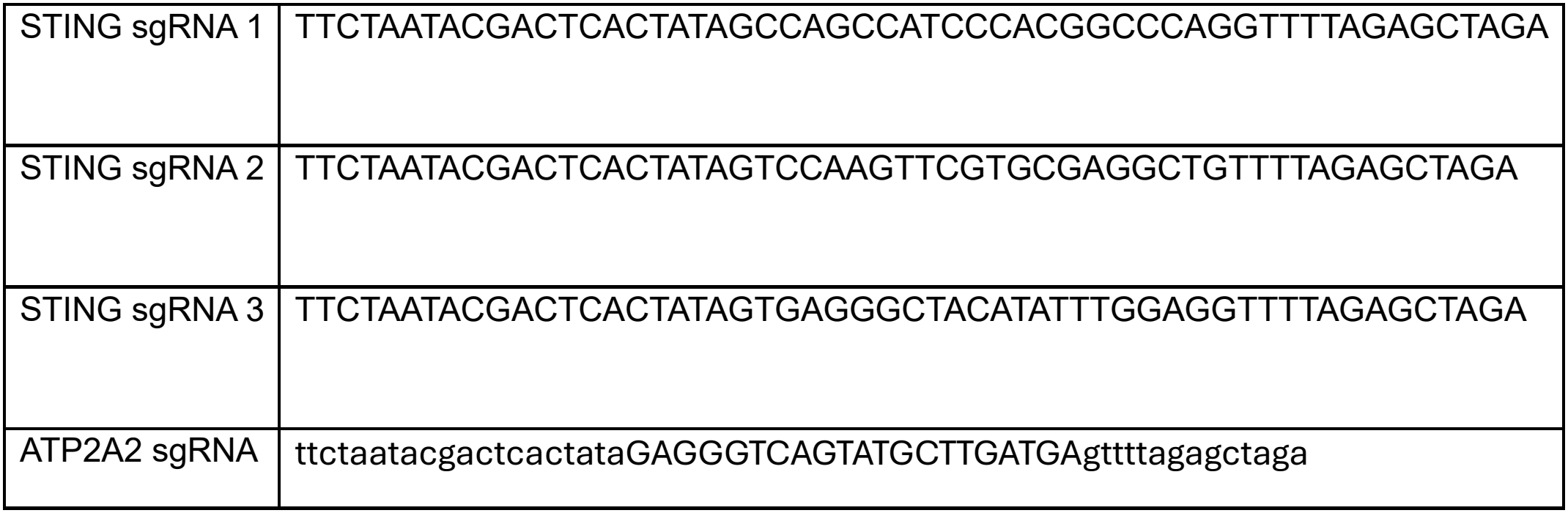

Antibodies

|  |  |  |
|---|---|---|
| STING (D1V5L) Rabbit mAb (Rodent Preferred) | CST | 50494S |
| Anti TUBA1 Mouse Monoclonal Antibody | Proteintech | HRP-66031 |
| Goat Anti-Mouse IgG Polyclonal Antibody (CF™ 488A) | Biotidum | BNC88 |
| TBK1/NAK Antibody | Cell Signaling Tech-nology | 3013S |
| Phospho-TBK1/NAK (Ser172) (D52C2) XP® Rabbit mAb | Cell Signaling Tech-nology | 5483S |
| Phospho-IRF3 (Ser396) Recombinant Rabbit Monoclonal Antibody (PSH06-75) - MA5-57852 | ThermoFisher | MA5-57852 |
| IRF-3 (D83B9) Rabbit Monoclonal Antibody | Cell Signaling Tech-nology | 4302S |
| Phospho-STING (Ser366) Polyclonal Antibody | ThermoFisher Scien-tific | PA5-105674 |
| ATP2A2/SERCA2 Antibody | Cell Signaling Tech-nology | 4388 |
| GAPDH antibody | GeneTex | GT239 |

Reagents

|  |  |  |
|---|---|---|
| RPMI 1640 [+] L-glutamine | Corning | 10-040-CV |
| Dulbecco’s Modified Eagle’s Medium (DMEM), Sterile, pH 7.0 - 7.4, With 4.5 g/L glucose, L-glutamine, sodium pyruvate, Liquid | Corning | 10-013-CV |
| FBS Qualified, USA Origin | Fisher Scientific | A3160502 |
| Penicillin Strept 100X | Corning | 30-002-CI |
| Phosphate-Buffered Saline without Calcium and Magnesium | Corning | 21-040-CV |
| HBSS (Hanks Balanced Salt Solution), 1x [+] calcium, magnesium [-] phenol red | Corning | 21-023-CV |
| EnGen® Spy Cas9 NLS | NEB | M0646M |
| EnGen sgRNA Synthesis Kit, S. pyogenes | NEB | E3322S |
| SE Cell Line 4D X Kit S (32 RCT) | Lonza | V4XC-1032 |
| Lipofectamine 3000 Transfection Reagent | ThermoFisher | L3000015 |
| Opti-MEM I Reduced Serum Medium | Thermo Fisher Sci-entific | 31985062 |
| BsmBI-v2 | NEB | R0739L |
| T4 DNA Ligase | NEB | M0202M |
| Polybrene Infection/Transfection Reagent, 1 mL, EMD Millipore TR-1003-G | Sigma-Aldrich | TR-1003-G |
| 16% Paraformaldehyde Aqueous Solution, EM Grade | Electron Micros-copy Sciences | 15710 |
| KAPA HiFi HS RM | Roche | 0000109579 |
| DNeasy Blood & Tissue Kit (250) | Qiagen | 69506 |
| QIAamp DNA FFPE Advanced Kit | Qiagen | 56604 |
| Total RNA Miniprep Kit | Monarch | T2010S |
| LunaScript RT SuperMix kit | NEB | 76559-410 |
| Luna® Universal qPCR Master Mix | NEB | M3003X |
| NativePAGE™ Bis-Tris Mini Protein Gels, 3 to 12%, 1.0 mm 15 well | ThermoFisher Sci-entific | BN1003BOX |
| Invitrogen™ NativeMark™ Unstained Protein Standard | ThermoFisher Sci-entific | LC0725 |
| NativePAGE™ Running Buffer Kit | ThermoFisher Sci-entific | BN2007 |
| NativePAGE™ Sample Prep Kit | ThermoFisher Sci-entific | BN2008 |
| NuPAGE™ Bis-Tris Mini Protein Gels, 4–12%, 1.0–1.5 mm, 17-well | ThermoFisher Sci-entific | NP0323BOX |
| NuPAGE™ MOPS SDS Running Buffer (20X) | ThermoFisher Sci-entific | NP0001 |
| NuPAGE™ LDS Sample Buffer (4X) | ThermoFisher Sci-entific | NP0007 |
| NuPage Transfer Buffer (20x) | ThermoFisher Sci-entific | NP00061 |
| PVDF Transfer Membranes, 0.45 µm, 1 Roll | ThermoFisher Sci-entific | 88518 |
| Pierce™ Blocker™ BSA Blocking Buffer in PBS | ThermoFisher Sci-entific | 37525 |
| RIPA Lysis and Extraction Buffer | ThermoFisher Sci-entific | 89900 |
| Halt™ Protease and Phosphatase Inhibitor Cocktail, EDTA-free (100X) | ThermoFisher Sci-entific | 78443 |
| Pierce™ SuperSignal™ West Pico PLUS Chemiluminescent Substrate | VWR | PI34577 |
| ChromoTek V5-Trap® Magnetic Agarose | Proteintech | v5tma |

Drugs

|  |  |  |
|---|---|---|
| 2',3'-cGAMP | MedChemExpress | HY-100564 |
| DMXAA | Invivogen | tlrl-dmx |
| MSA-2 | MedChemExpress | HY-136927 |
| Blasticidin, 100 mg (10 x 1 ml tubes) | VWR | MSPP-ANTBL1 |
| Puromycin Dihydrochloride Ult-Pr 25mg | Research projects international | P33020-0.025 |

Cell lines

| Name | Origin |
|---|---|
| 4T1 parental | Bakhoum lab |
| EO771.lmb | Bakhoum lab |
| 4T1 STING KO | Generated for paper |
| EO771.lmb STING KO | Generated for paper |
| 4T1 STING KO Dual reporter | Generated for paper |
| 4T1 ATP2A2 KO | Generated for paper |

## Acknowledgements

Research in the Laughney Lab is funded by the National Cancer Institute grants R01CA280572, R01CA256188, R01CA282762, the Burroughs Wellcome Fund, the Pershing Square Sohn Foundation, the Charles A. Freauff Foundation and the Irma T. Hirschl Trust. Research reported in this publication was also supported by the Office of the Director of the National Institutes of Health under Award Number S10OD019986 to Hospital for Special Surgery. A. Varela is supported by the NSF GRFP 231527. A. Ohnstad is supported by NCI F31CA294913. We thank P. Byrne, J. McCormick, and T. Baumgartner of the Weill Cornell Flow Cytometry Core Facility for their assistance with cell sorting; J. Xiang, A. Tan, C. Pan, J. Coughlin, and all other members of the Weill Cornell Genomics Resources Core Facility for their assistance with sequencing; A. Alonso and Y. Li of the Weill Cornell Epigenomics Core for their assistance with 10x scRNA-seq; D. Kohn for providing CHEDAR cells.

## Author Contributions

M.D. and A.O. conceived of the study, performed experiments, analyzed data, and wrote the manuscript. A.B. performed bioinformatic analysis and wrote the manuscript. M.H., A.A.V., and E.S. performed bioinformatic analysis and provided critical feedback. A.A. and M.A.D. performed experiments, oversaw animal studies, and provided critical technical support. E.G. provided critical feedback on animal studies. J.Z. and R.S. performed experiments. K.B. performed experiments and provided critical technical support. A.O. and S.M.K. performed mass spectroscopy experiments. J.L. and S.F.B. conceived of the study, supervised the study and provided critical feedback. A.M.L conceived of the study, supervised the study, provided funding, and wrote the manuscript.

## Materials Availability

All cell lines and plasmids described in this work will be made available to investigators through an institutional or third-party Material Transfer Agreement (MTA), upon reasonable request. Select plasmids will be submitted to Addgene upon manuscript acceptance.

## Extended Data Figures

**Extended Data Table 1.** Control STING alleles included in the SatSeq library. Control STING alleles used for assay calibration and biological interpretation. REF encodes the wild-type mouse STING transcript. STOP contains two early stop codons at the first two codons and serves as a null control. Literature-annotated controls include SAVI-associated variants V146L, N153S and V154M; cGAMP or DMXAA binding controls S161A, I229A, Y239S and N241A; the IRF3 activation-defective S365A and ΔCTT alleles; and STIM1-associated regulatory mutants RRAA, RRDD and ΔUPR.

| Control | Mutation | Phenotype | Reference |
|---|---|---|---|
| REF | None | Wild-type / Reference Sequence | This Study |
| STOP | P2*,Y3* | Null | This Study |
| V146L | V146L | SAVI | Liu, Y., et al. 2014 |
| N153S | N153S | SAVI | Liu, Y., et al. 2014 |
| V154M | V154M | SAVI | Liu, Y., et al. 2014 |
| S161A | S161A | Decrease in cGAMP-binding, Restores Sensitivity to DMXAA in human STING | Wu, J., et al. 2013 |
| I229A | I229A | Strongly decreases affinity for the synthetic compound 5,6-dimethylxanthenone 4-acetic acid (DMXAA). | Zhang, H., et al. 2015 |
| Y239S | Y239S | Strong decrease in cGAMP-binding. | Wu, J., et al. 2013 |
| N241A | N241A | Strong decrease in cGAMP-binding. | Wu, J., et al. 2013 |
| S365A | S365A | Abolished ability to activate IRF3. | Wu, J., et al. 2020 |
| RRAA | R330A,R333A | Reduced ability to bind STIM1. | Wu, J., et al. 2019 |
| RRDD | R330D,R333D | Abolished ability to bind STIM1. | Wu, J., et al. 2019 |
| ΔCTT | E339-I378del | Abolished ability to activate IRF3. | Wu, J., et al. 2020 |
| ΔUPR | S231-M342del | Abolished ability to bind STIM1. | Wu, J., et al. 2019 |

**Extended Data Fig. 1.**
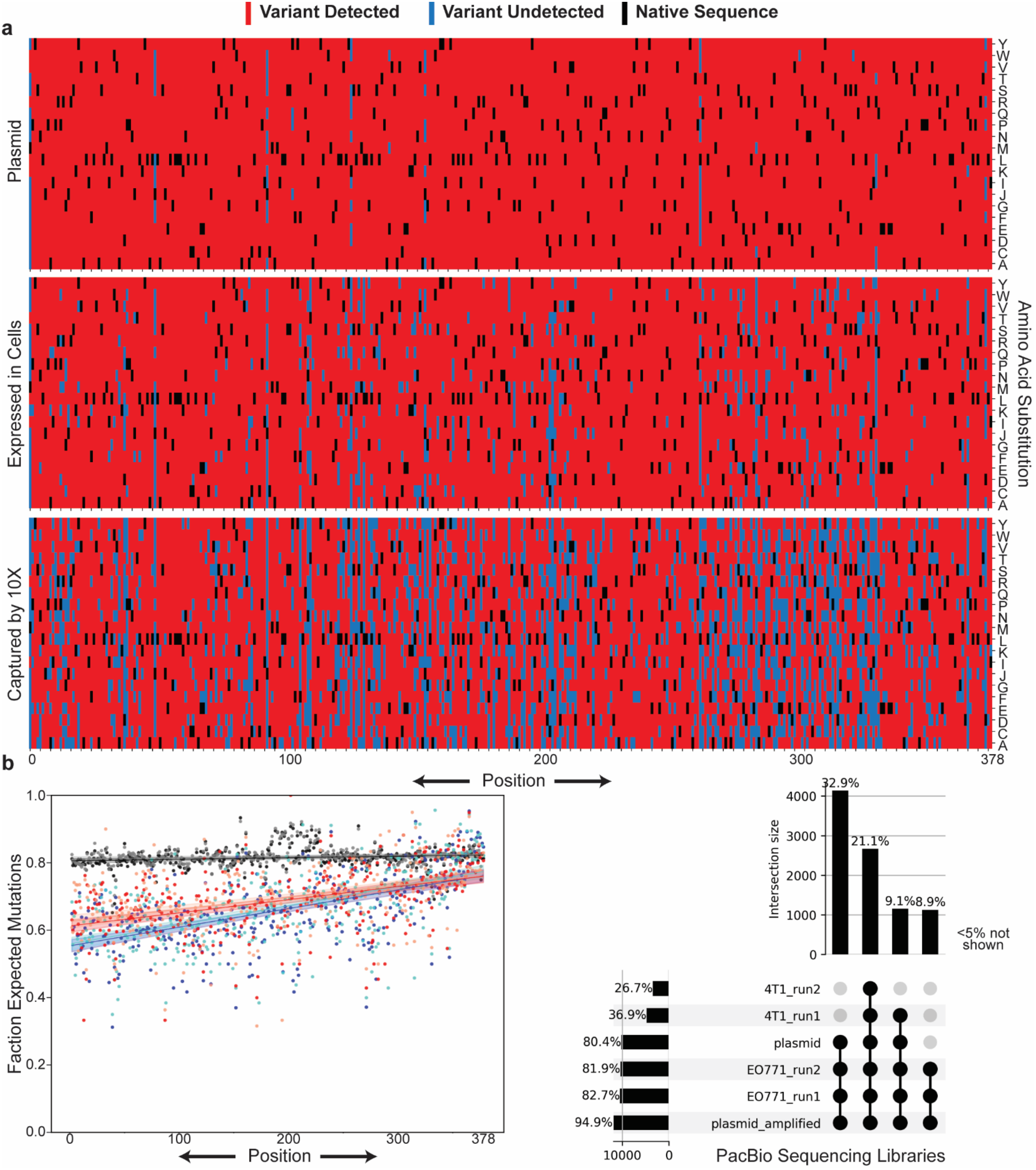
Long-read barcode assignment and error correction for SatSeq. **a,** Detection of STING variants by long-read sequencing in the plasmid library, after transduction into EO771.lmb cells and after recovery from 10x feature-barcode data. Black indicates the native reference residue while red and blue indicate detected and undetected substitutions respectively. The plasmid library recovered 7,092 of 7,182 possible single amino acid substitutions, corresponding to 98.7 percent coverage. After transduction into EO771.lmb cells, 6,638 of 7,182 variants were detected, corresponding to 92.4 percent coverage. The 10x feature-barcode data recovered 5,382 of 7,182 variants from EO771.lmb cells, corresponding to 74.9 percent coverage. **b,** Barcode-to-variant error analysis by PacBio HiFi sequencing. Left, observed barcode discordance and expected mutation fraction across STING position. Lentiviral recombination depended on the distance between the coding substitution and the 3′ UTR barcode, ranging from more than 20 percent for N-terminal mutations to less than 5 percent for C-terminal mutations. Right, overlap of barcode-to-variant assignments across PacBio sequencing libraries, including plasmid, amplified plasmid and transduced cell libraries. Barcode reassignment used recurrent high-confidence barcode-to-variant relationships across libraries. The final dictionary contained 524,208 unique DNA barcodes.

**Extended Data Fig. 2.**
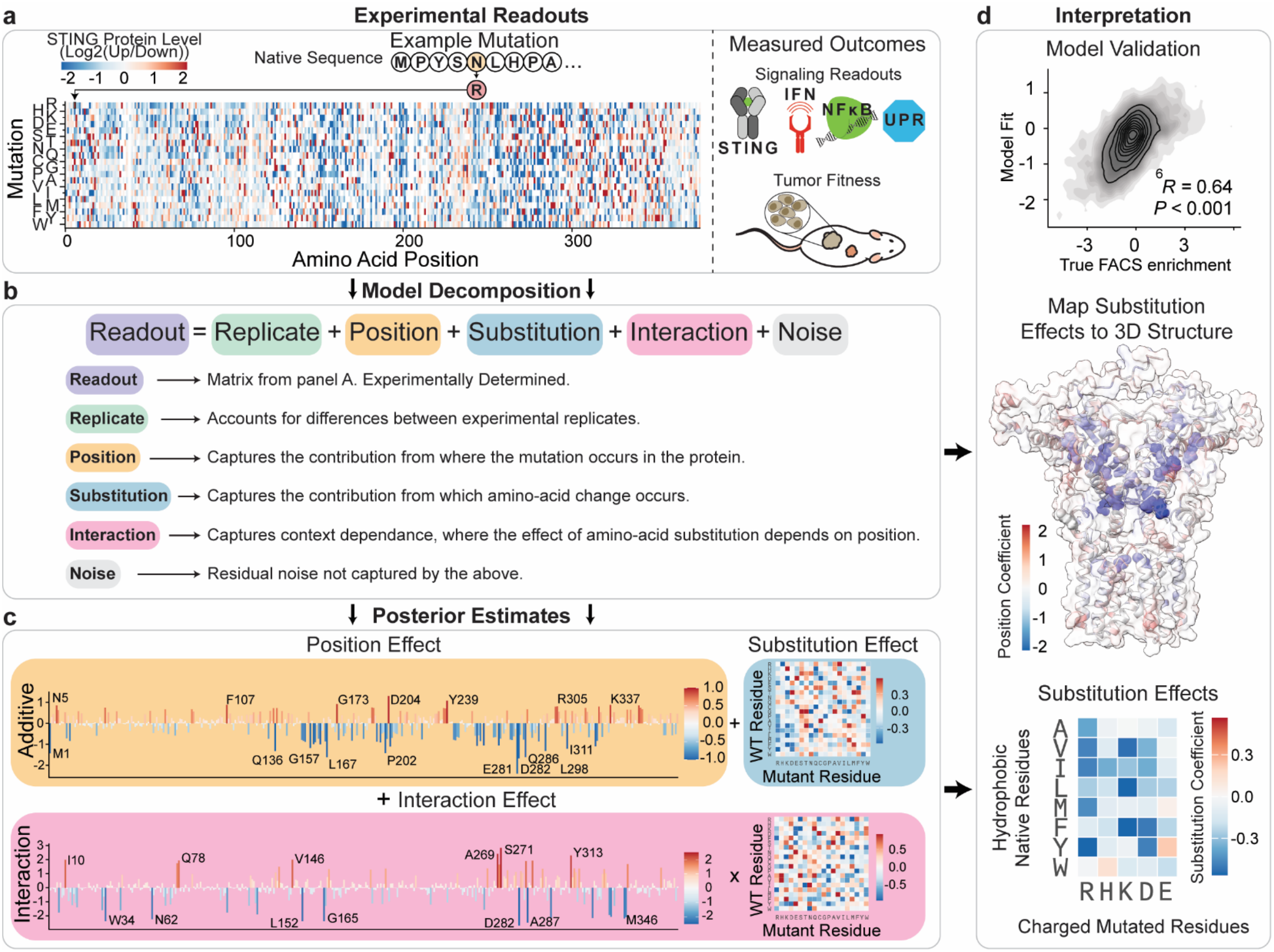
Bayesian mixed-effects decomposition of SatSeq readouts. **a,** Mutation-by-position maps summarize experimentally measured signaling and tumor-fitness phenotypes; a representative STING protein-level readout and example amino-acid substitution are shown. **b,** Each readout is decomposed into replicate-specific, position, amino-acid substitution, position-by-substitution interaction, and residual-noise components. **c,** Posterior estimates partition the observed signal into additive position and substitution effects and context-dependent interaction effects. **d,** Model performance is evaluated by comparing fitted and measured FACS enrichment values (R = 0.64, P < 0.001). Inferred position effects are projected onto the three-dimensional protein structure, and substitution effects are summarized across native and mutant residue classes.

**Extended Data Fig. 3.**
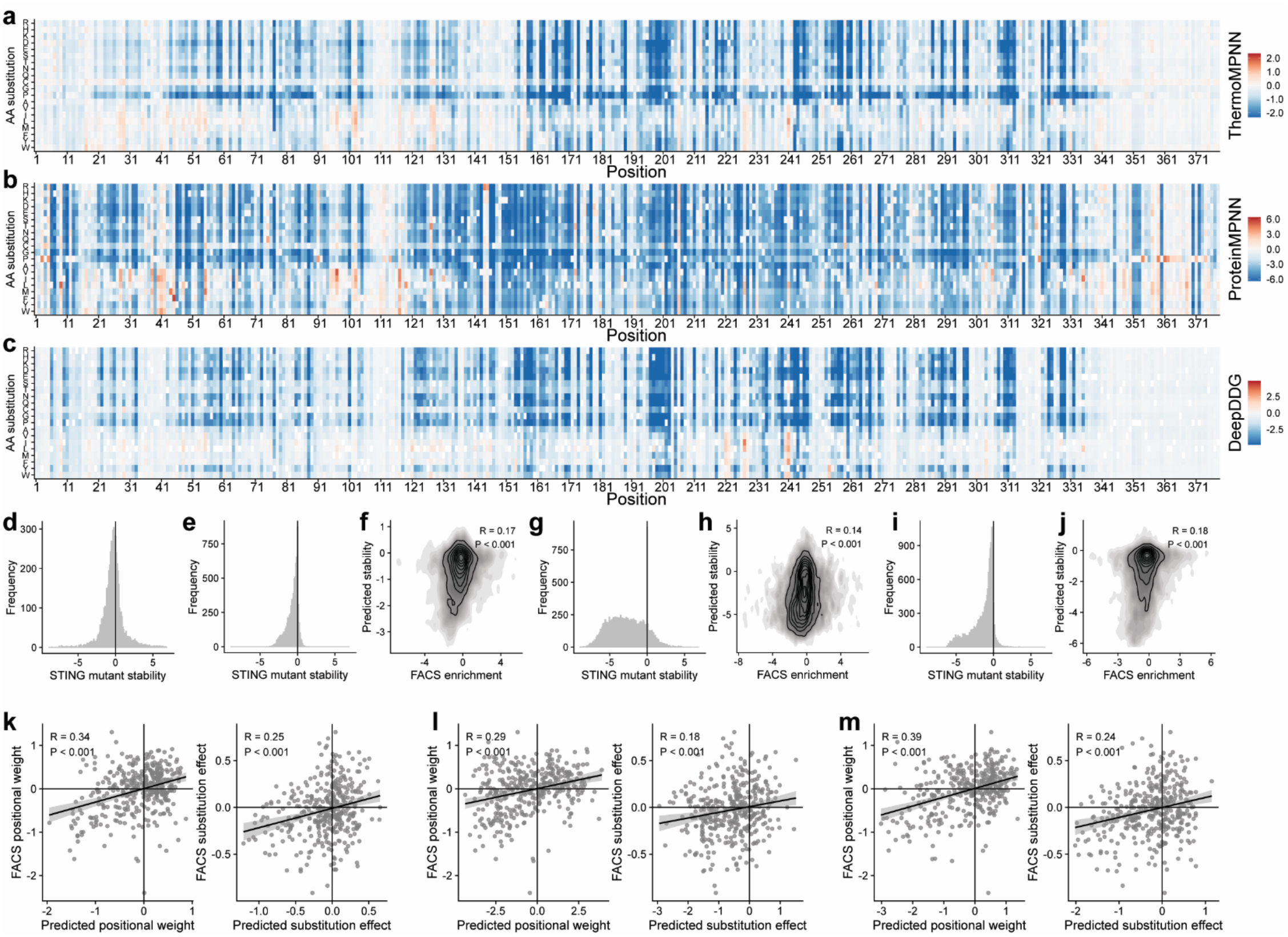
Computational stability predictions partially recover measured STING abundance. **a-c,** In silico mutational stability predictions for all single amino acid substitutions using ThermoMPNN **(a),** ProteinMPNN-ddG **(b),** and DeepDDG **(c).** Values are sign-adjusted so that predicted deleterious substitutions are negative. **d,** Distribution of experimentally measured STING abundance scores from anti-STING immunofluorescence and FACS sorting. **e, g, i,** Distributions of predicted mutational stability scores from ThermoMPNN, ProteinMPNN-ddG and DeepDDG. **f, h, j,** Pearson correlations between measured STING abundance and predicted stability. ThermoMPNN, R = 0.17, P < 0.001; ProteinMPNN-ddG, R = 0.14, P < 0.001; DeepDDG, R = 0.18, P < 0.001. **k-m, P**earson correlations improve when measured abundance and predicted stability are decomposed into positional and substitution components using the Bayesian mixed effects model. ThermoMPNN positional effect, R = 0.34, P < 0.001; ThermoMPNN substitution effect, R = 0.25, P < 0.001. ProteinMPNN-ddG positional effect, R = 0.29, P < 0.001; ProteinMPNN-ddG substitution effect, R = 0.18, P < 0.001. DeepDDG positional effect, R = 0.39, P < 0.001; DeepDDG substitution effect, R = 0.24, P < 0.001. The AlphaFold structural model used for prediction closely matched the reference STING cryo-EM structure, PDB 6NT5, with sequence alignment score = 1289 and RMSD = 1.079 Å.

**Extended Data Fig. 4.**
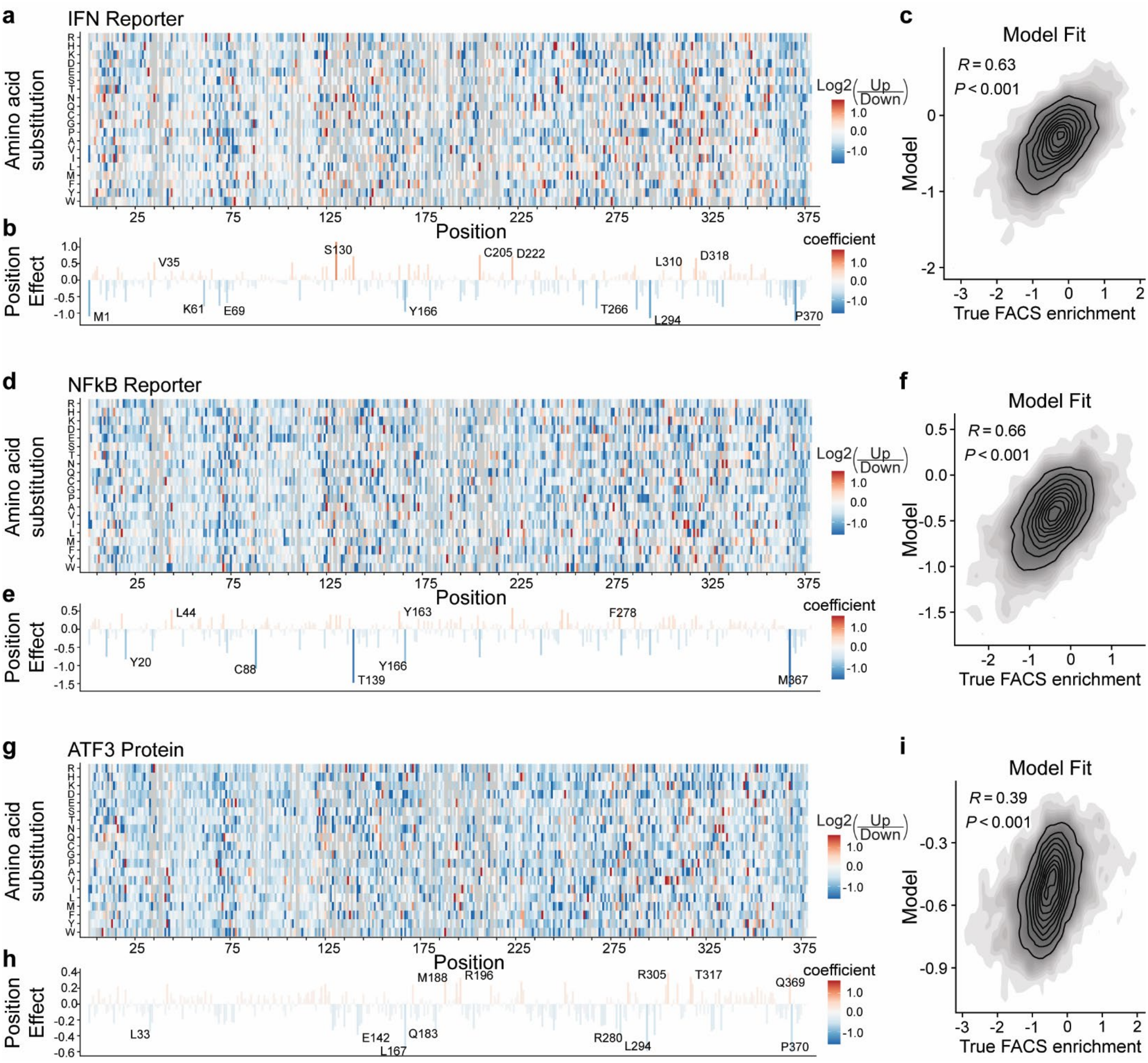
Functional reporters quantify STING responses to cGAMP stimulation. **a,** Variant effects on cGAMP-induced interferon reporter activity measured by FACS sorting and barcode sequencing (n = 3 replicates) **b**, Bayesian mixed effects decomposition of interferon reporter enrichment into additive positional effects. **c**, Model fit for interferon reporter enrichment, R = 0.63, P < 0.001. **d**, Variant effects on cGAMP-induced NF-κB reporter activity measured by FACS sorting and barcode sequencing (n = 3 replicates) **e**, Additive positional effects for NF-κB reporter enrichment. **f**, Model fit for NF-κB reporter enrichment, R = 0.66, P < 0.001. g, Variant effects on cGAMP-induced ATF3 immunofluorescence, used as a pooled FACS readout of unfolded protein response activity (n = 3 replicates). **h**, Additive positional effects for ATF3 enrichment. **i,** Model fit for ATF3 enrichment, R = 0.39, P < 0.001. For all heatmaps, red indicates enrichment in the reporter-high or ATF3-high fraction and blue indicates enrichment in the reporter-low or ATF3-low fraction. FACS scores are log2(RPM high/RPM low) per barcode. See Extended Data Fig. 2 for details on Bayesian mixed effects decomposition.

**Extended Data Fig. 5.**
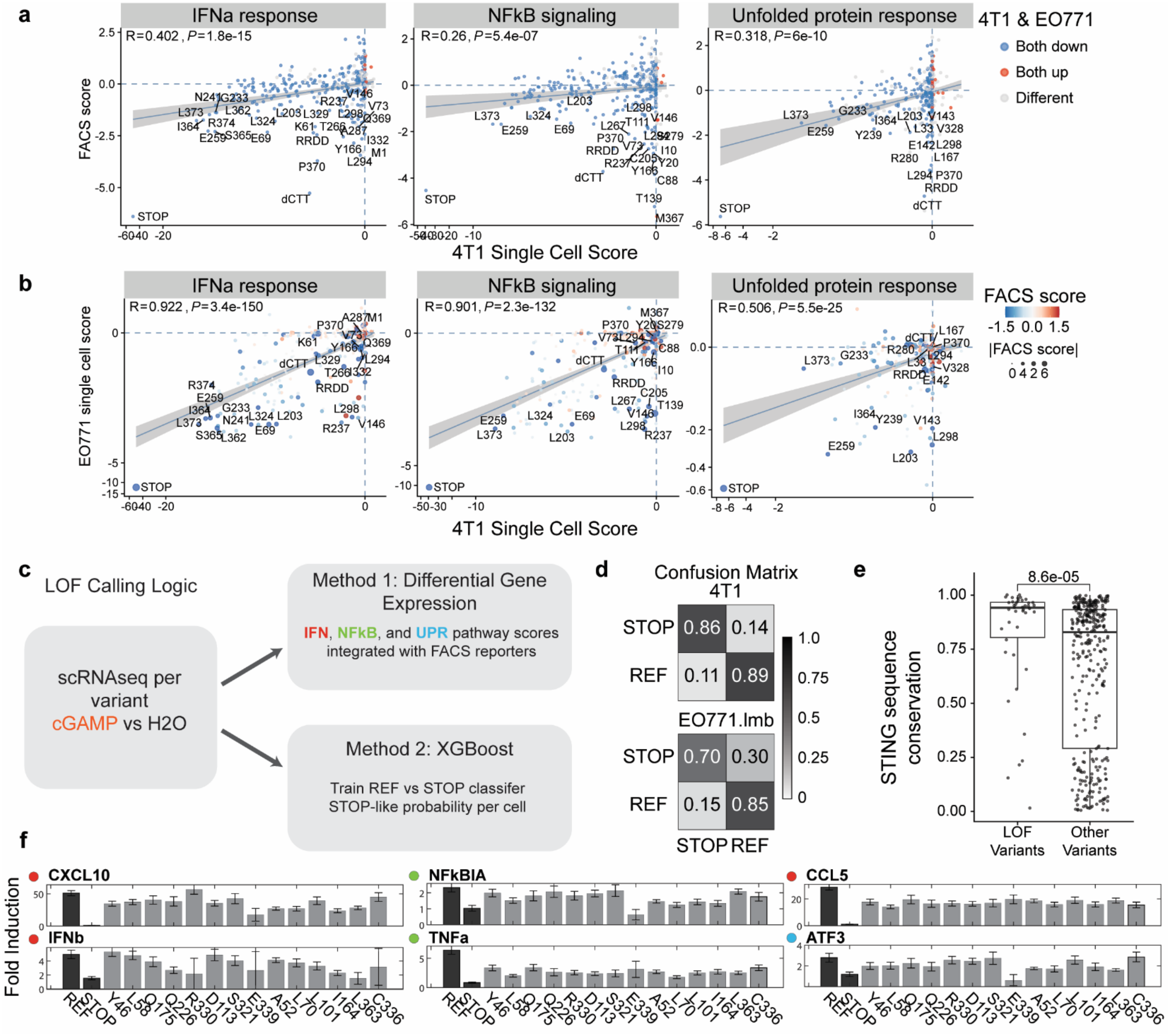
Identification and validation of STING loss-of-function variants. **a,** Correlation between FACS enrichment scores and single-cell pathway scores for interferon, NF-κB and unfolded protein response. Interferon, R = 0.402, P = 1.8 x 10^-15; NF-κB, R = 0.260, P = 5.4 x 10^-7; unfolded protein response, R = 0.318, P = 6 x 10^-10. b, Cross-cell-line correlation of pathway-specific single-cell scores for interferon, NF-κB and unfolded protein response pathways. Interferon, R = 0.922, P = 3.4 x 10^-150; NF-κB, R = 0.901, P = 2.3 x 10^-132; unfolded protein response, R = 0.506, P = 5.5 x 10^-25. **c**, Schematic of the LOF-calling framework. Single-cell RNA-seq profiles were generated for individual STING variants following cGAMP or H₂O treatment and analyzed using two complementary approaches (n = 47517 4T1 cGAMP cells, 61268 4T1 H₂O cells, 41900 EO771.lmb cGAMP cells, and 52088 EO771.lmb H₂O cells). In Method 1, differential gene-expression signals were summarized as IFN-, NF-κB-, and UPR-pathway response scores and integrated with FACS reporter measurements. In Method 2, an XGBoost classifier trained on REF and STOP cells assigned a STOP-like probability to each cell. d, Normalized confusion matrix summarizing XGBoost classification performance for the “Other” and “REF + cGAMP” classes for 4T1 and EO771.lmb cell lines. A.U.C. for each cell lines model was 0.9 and 0.91 respectively. **e**, Mammalian STING sequence conservation for positions classified as loss of function (n = 42) versus all other positions (n = 336) P = 8.6 x 10^-5. Box plots show median, interquartile range and whiskers are 1.5 IQR. Statistical test: Wilcoxon two-sided. f, Validation of selected variants using representative IFN-associated readouts (CXCL10, IFNβ, and CCL5), NF-κB-associated readouts (NFKBIA and TNFα), and the UPR-associated readout ATF3. Bars show fold induction for REF, STOP, and the indicated STING variants; error bars represent SEM from 3 independent biological replicates and 4 technical measurements each. Colored symbols identify the pathway represented by each readout.

**Extended Data Fig. 6.**
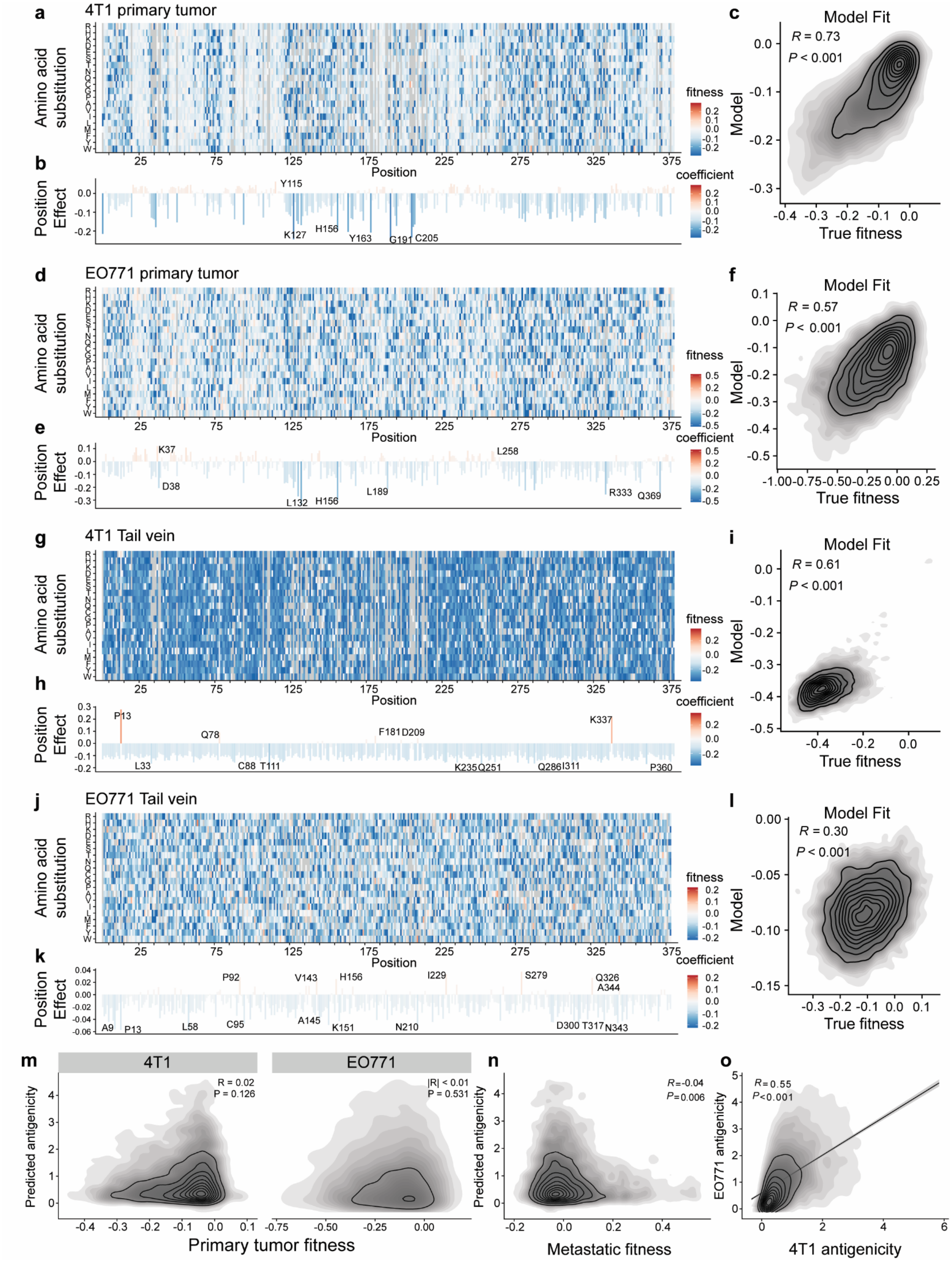
**Position and substitution models of *in vivo* STING fitness and antigenicity**. **a**, Variant effects on barcode relative abundance after 4T1 primary tumor selection, quantified as log2 fold change relative to REF barcodes. (n = 30 mice) **b**, Bayesian mixed effects decomposition of 4T1 primary tumor fitness into additive positional component. **c**, Correlation between observed and model-fitted 4T1 primary tumor fitness, R = 0.73, P < 0.001. **d-f**, Corresponding analysis for EO771.lmb primary tumor fitness. Model fit, R = 0.57, P < 0.001. (n = 10 mice) **g-i**, Corresponding analysis for 4T1 tail-vein lung colonization fitness. Model fit, R = 0.61, P < 0.001. (n = 28 mice) **j-l**, Corresponding analysis for EO771.lmb tail-vein lung colonization fitness. Model fit, R = 0.30, P < 0.001. (n = 10 mice) m, Correlation between predicted variant antigenicity and primary tumor fitness. 4T1, R = 0.02, P = 0.126; EO771.lmb, |R| < 0.1, P = 0.531. **n**, Correlation between predicted variant antigenicity and 4T1 metastatic fitness, R = -0.04, P = 0.006. **o**, Correlation between predicted antigenicity scores across TNBC cell lines, R = 0.55, P < 0.001.

**Extended Data Fig. 7.**
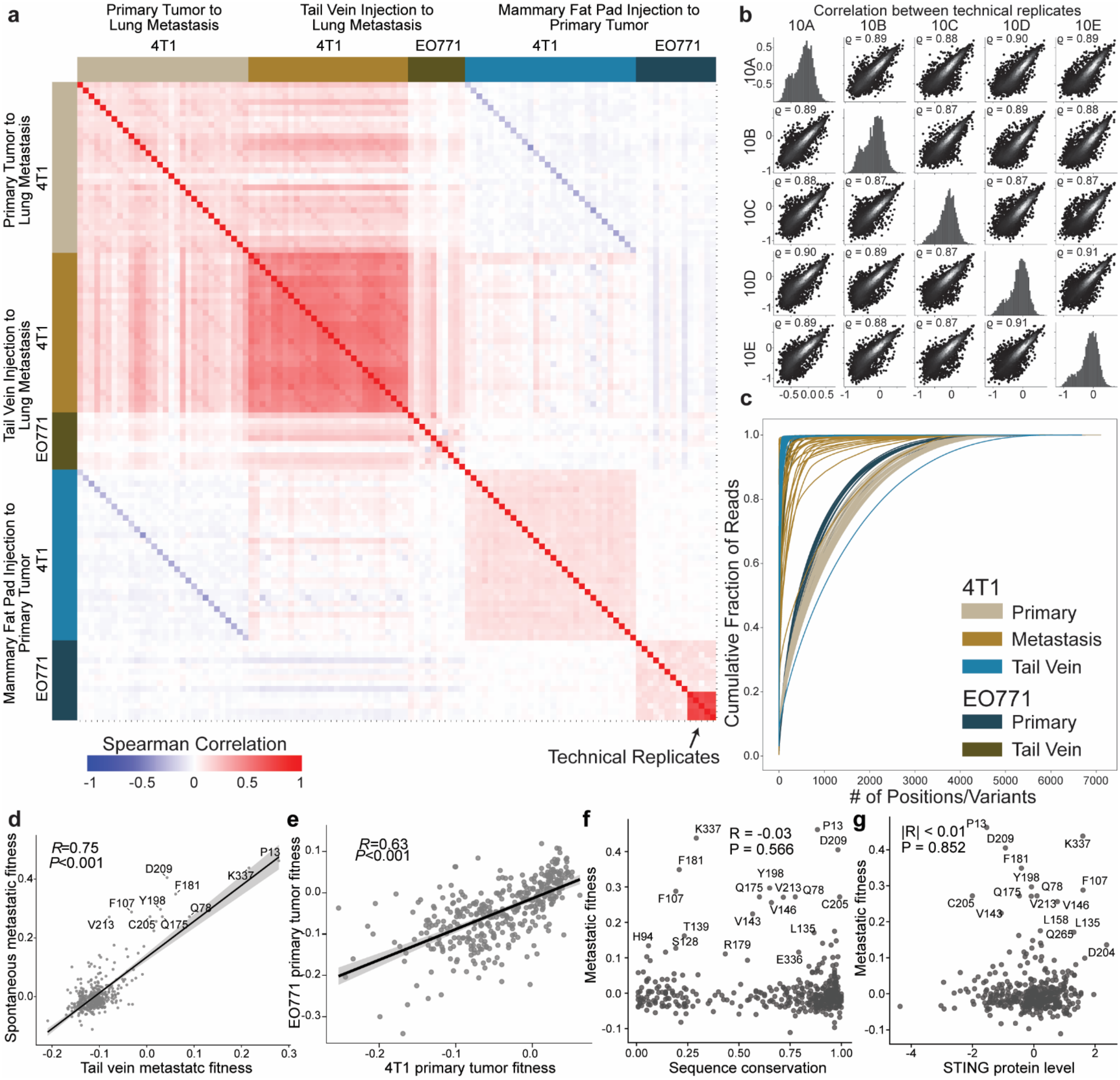
**Reproducibility of *in vivo* SatSeq fitness measurements**. **a**, Spearman correlation heatmap across *in vivo* SatSeq experiments. Fitness was measured from the injected cell population to primary tumor, from the injected cell population to tail-vein lung colonization or from matched primary tumor to lung metastasis. Experiments include 4T1 tail-vein (n = 28 mice), 4T1 spontaneous metastasis (n = 30 mice), 4T1 primary tumor (n = 30 mice), EO771.lmb tail-vein (n = 10 mice) and EO771.lmb primary tumor (n = 10 mice) samples. **b**, Correlation of five independently processed technical replicates from a primary tumor sample extracted from the same mouse. Replicate barcode estimates were highly concordant, rho = 0.87 to 0.91, P < 0.001. **c**, Cumulative fraction of barcode reads for EO771.lmb primary tumor and tail-vein samples and 4T1 primary tumor, spontaneous metastasis and tail-vein samples. Each line represents one mouse. **d**, Correlation between 4T1 spontaneous metastasis fitness and 4T1 tail-vein fitness rho = 0.75 P < 0.001. **e**, Pearson correlation between primary tumor fitness measured in EO771.lmb and 4T1 models. R = 0.63, P < 0.001. **f**, Pearson correlation between Metastatic fitness and Mammalian sequence conservation. R = -0.03, P = 0.566. **g**, Pearson correlation between spontaneous metastatic fitness and STING protein levels determined by FACS (see Figure 1). |R| < 0.01, P = 0.852.

**Extended Data Fig. 8.**
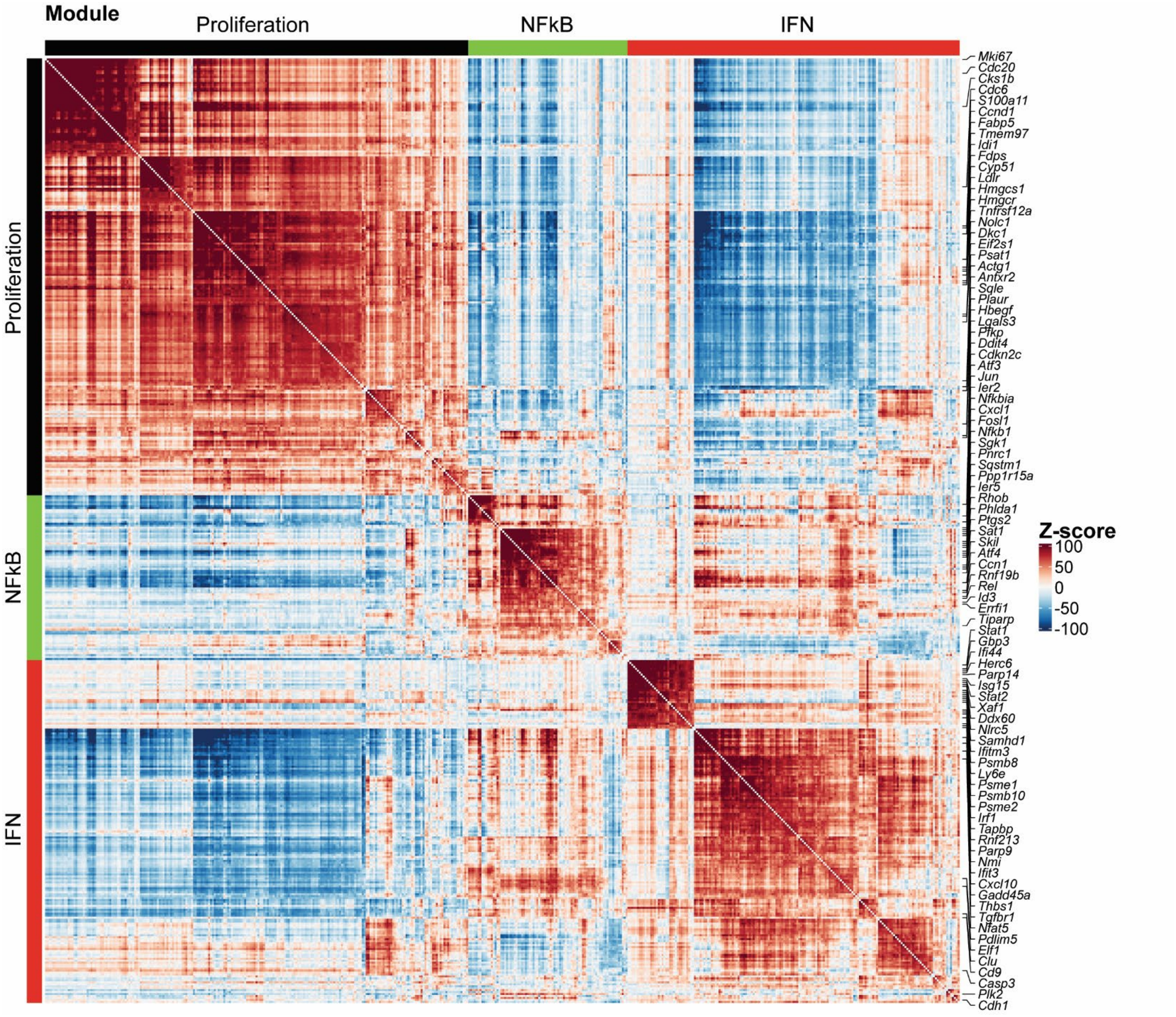
***In vivo* STING-associated transcriptional modules in primary tumors**. Hotspot gene co-expression clustergram of differentially expressed genes from 4T1 tumor cells recovered from primary tumors after mammary fat pad implantation of the STING SatSeq library. Modules correspond to proliferation, interferon and NF-κB or stress-associated programs. Color scale shows gene-gene co-expression Z-score.

**Extended Data Fig. 9.**
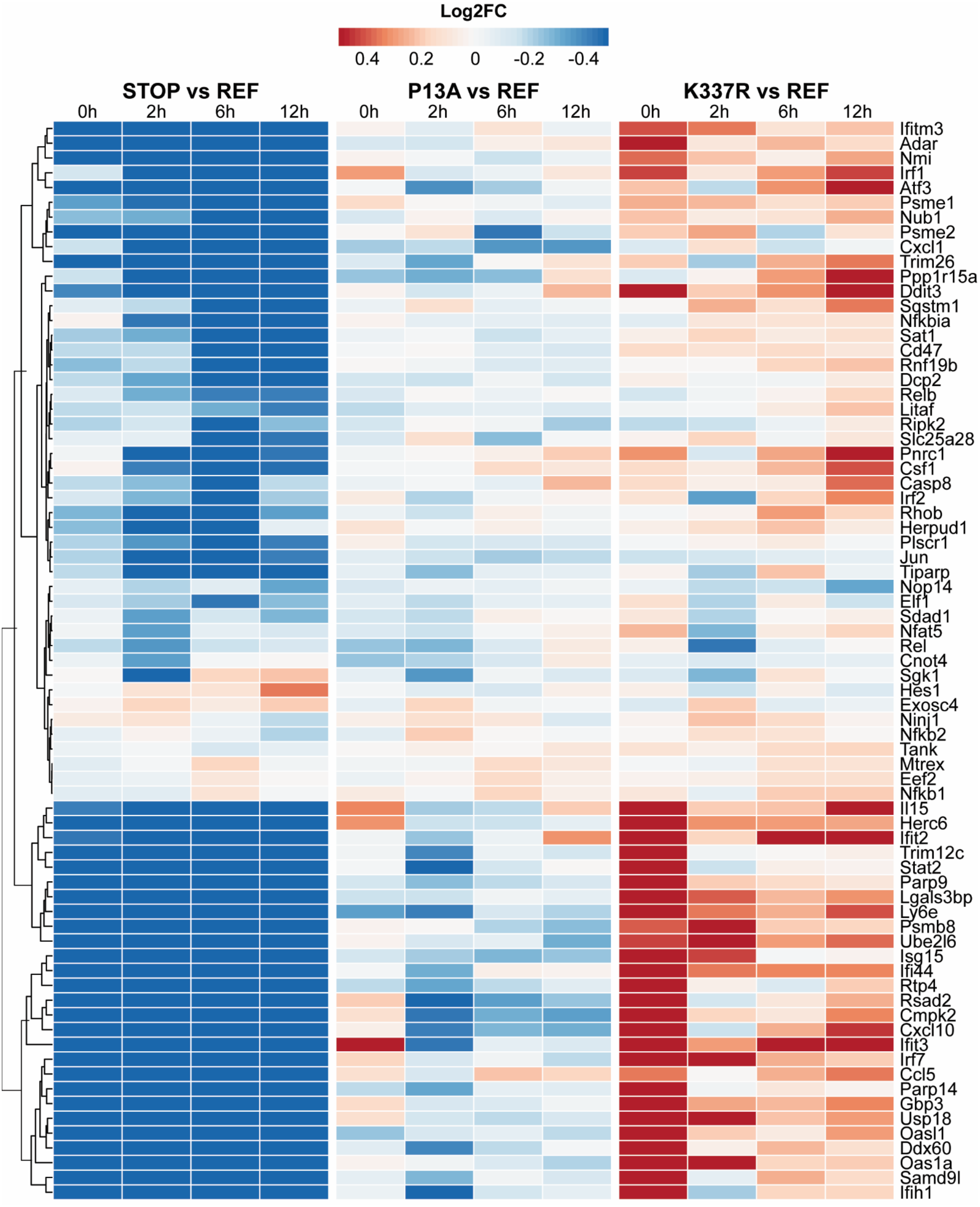
Transcriptional dynamics of metastatic STING variants following cGAMP induction. Bulk RNA-seq was performed on REF and STOP controls and the P13A and K337R STING variants at 0, 2, 6, and 12 h after cGAMP induction. The heat map shows the log fold change in transcripts-per-million (TPM) values relative to the REF control, for the STING-dependent genes presented in Fig. 2B. Displayed columns represent STOP, P13A, and K337R samples with annotation bars indicating variant and sampling time. Genes are grouped by K-means clustering. Red and blue denote increased and decreased expression relative to REF, respectively.

**Extended Data Fig. 10.**
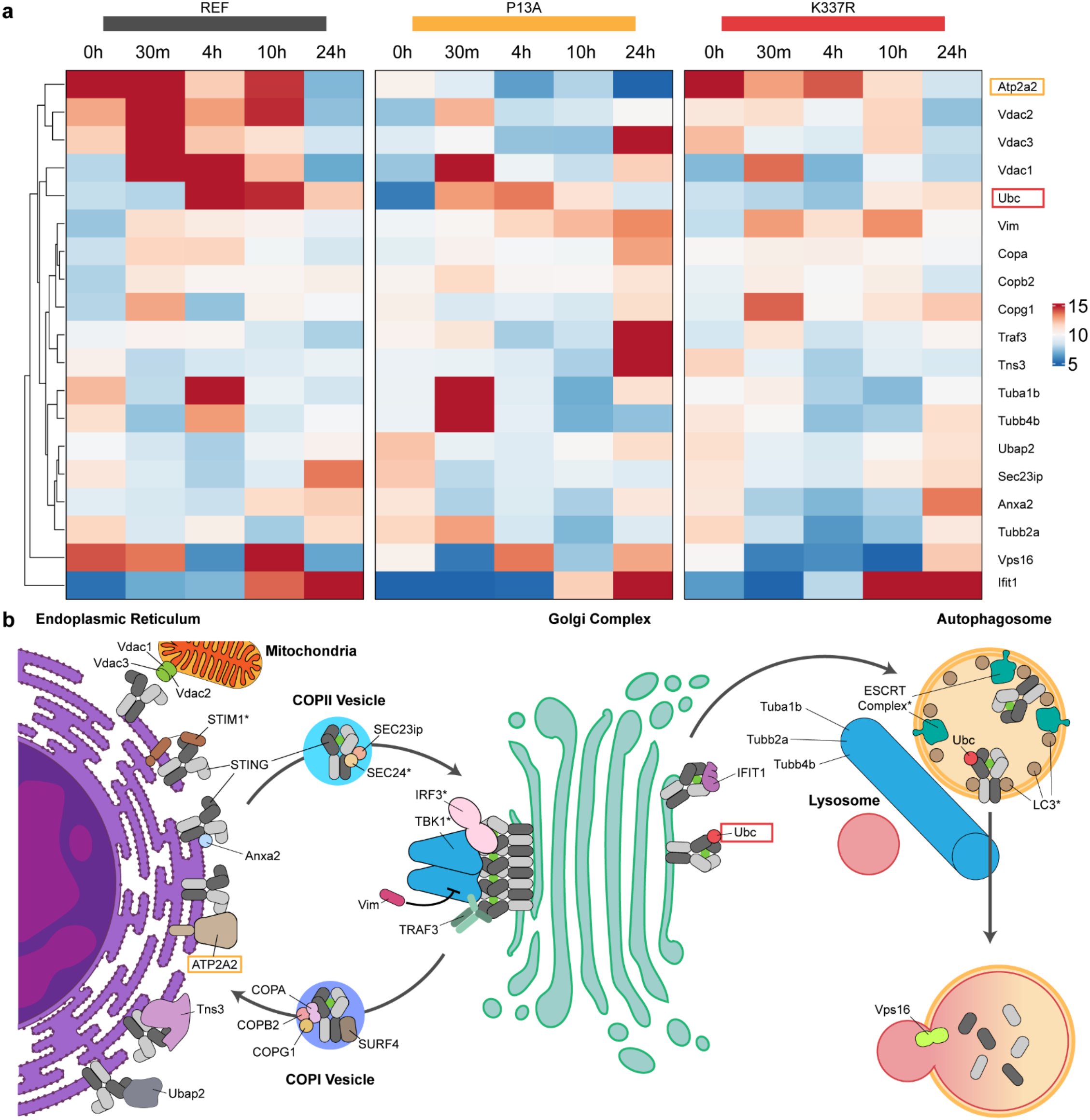
Metastatic STING variants alter binding partner interactions. **a**, Co-Immunoprecipitation and Mass-spectrometry data for REF, P13A, and K337R STING variants before and after stimulation with cGAMP at the indicated timepoints in 4T1 cells. Co-immunoprecipitation was performed on V5-STING. Eluates from V5 nanobody beads were labeled with TMT and subject to LC-MS. Each reporter ion channel was summed across all quantified proteins and normalized so that 10 indicates no change in relative abundance. Less than 10 or greater than 10 is a decrease and increase of protein relative abundance respectively. Variants that showed a consistent binding trajectory to STING over time were selected for further follow-up. n=1. **b**, Schematic of STING binding partners and their subcellular locations. Binding partners detected by Co-Immunoprecipitation and mass-spectrometry are listed. Key binding partners that were not detected are annotated with a *. Proteins that showed reduced binding to specific STING variants by mass-spec are highlighted in orange for P13A and red for K337R.

